# Mucosal Wesselsbron virus infection of neonatal lambs reveals features resembling yellow fever hepatitis with neutrophil-enriched immunopathology

**DOI:** 10.64898/2026.12.09.772500

**Authors:** Francisco Brito, Llorenç Grau-Roma, Damián Escribano, Marta Zimoch, Aurélie Godel, Noelle Trummer, Kemal Mehinagic, José J Cerón, Nicolas Ruggli, Artur Summerfield, Charaf Benarafa, Obdulio García-Nicolás

**Author notes:** Corresponding author (OGN). These authors contributed equally to this work (Francisco Brito, Llorenç Grau-Roma, Damián Escribano).

## Abstract

Wesselsbron virus (WSLV), a zoonotic mosquito-borne orthoflavivirus closely related to yellow fever virus (YFV), naturally infects livestock and causes severe hepatitis. However, mechanisms determining transmission and disease severity are poorly understood. In this study, a mucosal WSLV infection model was established in neonatal lambs using naturally occurring viral loads.

After oral or nasal inoculation, WSLV efficiently infected lambs (9 of 10), resulting in viremia, fever, and progressive jaundice; one-third developed severe hepatorenal dysfunction and mortality was comparable to that reported in natural field outbreaks. High hepatic viral loads correlated with panlobular necrosis, elevated biochemical markers of liver injury and renal dysfunction, similar to findings reported in severe human yellow fever hepatitis.

In convalescent lambs, early innate immune responses (including systemic IFN-α) evolved to robust B and T cell responses, high neutralizing antibody titers, and clearance of viremia. In contrast, severely ill lambs showed lower IFN-α responses, minimal adaptive immune activation, and low neutralizing titers. The neutrophil degranulation Reactome pathway was identified as the most prominently enriched pathway in all infected animals. This enrichment was more pronounced in severely ill lambs, as indicated by increased tissue myeloperoxidase (MPO) positivity on immunohistochemistry and upregulation of genes associated with neutrophil recruitment (CXCL8 or CCL20) and accumulation (S100A8/A9/A12). Markedly increased hepatic MPO immunopositivity supported extensive neutrophil infiltration and degranulation. Neutrophil recruitment showed a strong correlation with viral load and tissue injury severity. In contrast, convalescent lambs exhibited strong enrichment of NK and T cell modules.

These findings establish WSLV-infected neonatal lambs as a physiologically relevant natural host large-animal model for orthoflavivirus-induced hepatitis and identify neutrophil recruitment and degranulation as a key component of the innate response following viral infection. The platform enables mechanistic dissection of orthoflavivirus hepatitis and the evaluation of therapeutic interventions.

**Author Summary:** Wesselsbron virus (WSLV) is a neglected mosquito-borne virus of sub-Saharan Africa, closely related to yellow fever virus, that infects sheep, cattle, and goats, and also people, causing fever, jaundice, and liver disease that can be fatal in livestock. Why some infected animals develop severe disease has remained unclear. Using virus amounts equal to those released in the milk and nasal secretions of naturally infected ewes, we confirmed that the virus can infect lambs through the nose and mouth. A third died, matching mortality described during natural outbreaks. This shows the virus can spread without mosquitoes.

Infected lambs showed an early antiviral response, followed by rising levels of virus-blocking antibodies as the virus cleared from survivors’ blood. All infected animals developed jaundice, reflecting liver damage, which was massive in lambs that died. In these animals, we found a strong neutrophil response to the infection; the more neutrophils we found, the more virus and tissue damage the animal had. Lambs that recovered instead showed activation of other immune cells that help control infection. Because the disease closely resembles severe yellow fever in people, infected lambs offer a natural, realistic model for studying these liver infections and testing treatments.

## Introduction

Wesselsbron virus (WSLV) is a mosquito-borne orthoflavivirus that belongs to the yellow fever virus (YFV) serocomplex of orthoflaviviruses and is also genetically closely related to YFV [1]. First identified in 1955 in the liver of an aborted lamb in South Africa [2], WSLV has since been detected in mosquitoes, farm animals (cattle, goats, sheep, and dromedary camels), wild mammals, and humans [3]. The description of natural and experimental infections has been most detailed in sheep. WSLV causes fetal malformations and abortions, and clinical disease ranges from subclinical to fever, respiratory distress, and necrotizing hepatitis with jaundice, with mortality rates reaching 27% in lambs [4–7]. In humans, only a few dozen WSLV confirmed cases have been reported, mostly from South Africa, the Central African Republic, and Senegal [3, 8]. Patients present typically with dengue-like symptoms (fever, myalgia, headache), occasional encephalitis, and hepatic disease, which is a recurrent feature among the reported cases [2, 3, 8, 9]. WSLV infection has been largely neglected in diagnosis in endemic sub-Saharan Africa where the virus circulates in pastoral regions, and livestock infection represents a zoonotic risk [9]; a better understanding of the mechanisms underlying WSLV pathology in the natural sheep host provides relevant information applicable to both veterinary disease control and human disease prevention in a One Health framework.

We recently established that WSLV transmits to lambs from infected ewes via milk consumption independently of mosquito vectors [7]. In this study all WSLV-infected animals, including lambs, developed acute hepatitis, that was severe in some cases [7]. In a complementary study, we further characterized WSLV-induced hepatitis in sheep using machine-learning-driven digital histopathology [10]. These studies confirmed that WSLV exhibits a strong tropism for the liver, showing a robust association between hepatic viral RNA levels, hepatic necrosis, inflammatory cell infiltration (mostly T cells and histiocytes), and biochemical markers of liver injury [7, 10], pointing to the hepatic immune response as a critical variable of WSLV pathology.

Historically, Yellow fever (YF) has been considered one of the most dangerous infectious diseases. It remains a major cause of severe viral hepatitis in tropical regions of Africa and South America [11] with mortality rates of 30-50% [12, 13]. Recent outbreaks in Brazil (2017-2018) and sub-Saharan Africa (2023-2024) have emphasized the public health burden of YFV-induced fulminant hepatitis and the critical need to understand disease mechanisms [14, 15]. Although several animal models for studying YF have been developed, including mice, hamsters, and non–human primates (NHP), each of them reproduces only partial aspects of the human pathogenesis [13, 16]. Rodent models have important limitations, such as marked species-specific differences from humans, the need for immunodeficient mice or adapted viral strains and, in the case of hamsters, relatively limited immunological tools [16]. While NHP reproduce human-like disease, their use is limited by high cost, the need for specialized facilities, and ethical considerations [13, 16]. Altogether, these limitations underline the need for large-animal models that recapitulate the clinical, histopathological, and immunological features of severe orthoflavivirus–induced hepatitis. Our WSLV-infected sheep model addresses this gap, as sheep are a natural host for the virus and develop hepatitis of varying severity, recapitulating the range of disease observed under field conditions.

In this study, we demonstrated mucosal (oral and nasal) WSLV infection in neonatal lambs exposed to natural viral loads shed by infected ewes. This is relevant for WSLV transmission dynamics in animals and humans, as it proves the viral efficiency to infect a susceptible host through a single mucosal exposure. It highlights the risk of infection through consumption of contaminated raw dairy products, handling of infected animals, or their contaminated bodily fluids. We further characterized viral dynamics, clinical course, biochemical alterations, and the systemic and hepatic immune responses associated with disease progression and outcome. These findings revealed marked similarities between hepatitis in WSLV-infected lambs and hepatitis caused by YFV in humans, with similar alterations of biochemical parameters, immune activation, and hepatic lesions, including high liver damage scores and a prominent neutrophil involvement in severe cases. Altogether, the presented data support the use of WSLV infection in sheep as a novel physiologically relevant natural large-animal model of orthoflavivirus-induced hepatitis, providing an experimental platform to study mechanisms of severe hepatitis caused by YFV and related viscerotropic orthoflaviviruses.

## Results

### Oral and nasal exposure to WSLV results in productive infections and disease in lambs

In a previous study, we demonstrated that WSLV transmission from infected ewes to their lambs is associated with high viral titers in milk and abundant viral RNA in nasal secretions [7]. To determine whether mucosal exposure is sufficient to establish infection, newborn lambs were inoculated orally or nasally with WSLV rSA999 using viral loads matching infectious virus titers quantified in the milk and nasal secretions of the ewes of our previous study (Fig 1A). Mucosal inoculation established infection in most of the challenged lambs (oral 4/5; nasal 5/5) and resulted in decreased weight gain compared to uninfected controls (Fig 1B).

**Fig 1.**
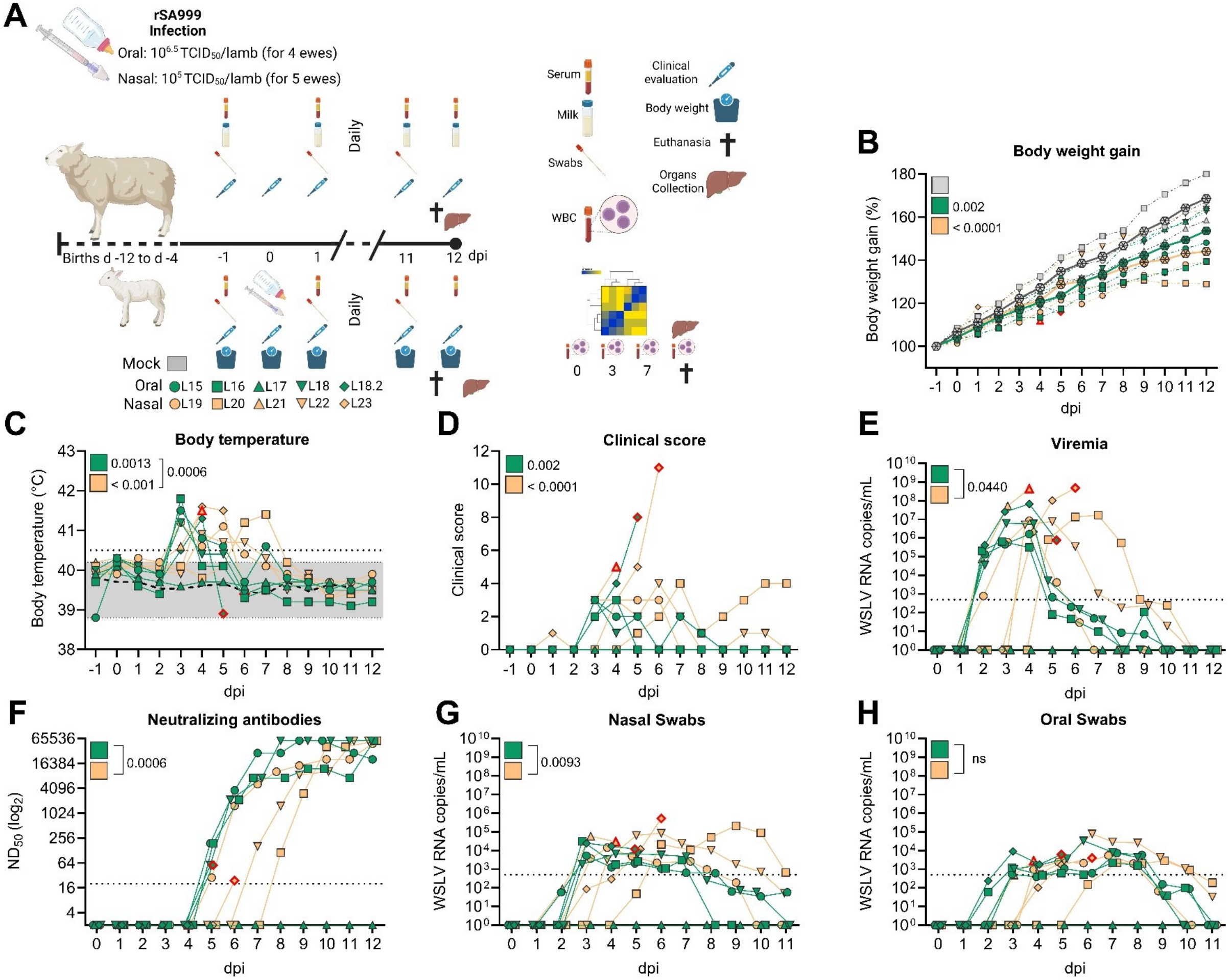
Mucosal WSLV inoculation establishes productive infection and causes acute disease in neonatal lambs. (**A**) Experimental design of animal study. Lactating ewes and their corresponding newborn lambs were allocated into 3 groups in order of lambing. The lambs from 2 groups (5 lambs per group) were inoculated with WSLV rSA999, at 10^6.5^ TCID_50_/lamb through the oral route, or at 10^5^ TCID_50_/lamb through the nasal route, and the third group with 3 lambs served as mock-infected control group. Daily monitoring included body temperature, clinical score, and body weight of the lambs. Swabs and blood were sampled from all animals, and milk was collected from ewes. (**B**) Relative body weight gain of the lambs is given in percentage of initial weight at day -1 prior to inoculation, with dashed lines connecting points from individual animals, solid line connecting points of the group average for each day. (**C**) Body temperature of the WSLV-inoculated lambs, with the dotted line indicating fever threshold (40.5 °C), the gray shadow indicating the maximum and minimal physiological body temperature of the lambs, and the dashed black line showing the average value for each second day. (**D**) Clinical score of the WSLV-inoculated lambs. (**E**) Viremia determined by RT-qPCR in serum samples from the WSLV-inoculated lambs. (**F**) Neutralizing antibody titers in daily serum samples from WSLV-inoculated lambs, the dotted line indicates limit of detection (LOD; ND50 = 20; (**F**). WSLV RNA copies in nasal (**G**) and oral (**H**) swabs from WSLV-inoculated lambs, a dotted line indicates the LOD (500 RNA copies/mL; E, G, H). Distinct symbols represent different animals in each WSLV-inoculated group; severely ill animals are shown with a red bold symbol on the day they reached humane endpoints or died. Reference baseline control values are from previously published measurements obtained using identical protocols [7]. Differences between groups were analyzed by one-way ANOVA with Tukey post hoc test for comparing the area under the curve (AUC). The p values for significant differences between the infected groups and the base line references are shown next to the group label. Differences between the two infected groups are shown with a bracket. Panel A was created in BioRender. García-Nicolás, O. (2026) https://BioRender.com/rzzvmog

Orally inoculated lambs simultaneously developed fever (≥40.5 °C) on day 3 post-infection (dpi), whereas nasal inoculation resulted in an asynchronous fever onset between 3 and 6 dpi (Fig 1C). Clinical signs of disease, including dyspnea, anorexia, lethargy, and jaundice, were observed during the febrile phase lasting from 2 to 8 days. While most animals recovered, three of nine infected lambs (33%) developed severe disease with marked jaundice. One of these animals was found dead in the morning at 5 dpi (L21; last blood samples collected on 4 dpi), while the other two reached humane endpoints at 5 and 6 dpi (Fig 1D), consistent with previously reported mortality rates during natural WSLV outbreaks [2, 17].

In infected lambs, viremia peaked within 48 h after first detection and was rapidly cleared by 5–6 dpi in surviving animals (Fig 1E). In these animals, the decline in viral load coincided with emergence of neutralizing anti-WSLV antibodies (Fig 1F). The uninfected lamb (L17) in the orally challenged group did not develop viremia and did not seroconvert. One nasally inoculated lamb developing severe disease (L21) did not produce detectable neutralizing antibodies. Viral RNA was detected in nasal and oral secretions for 5–10 days, even after viremia had resolved (Fig 1G, H). Despite detectable viral RNA shedding in the lambs, no viral RNA was detectable in mucosal swabs, milk, and blood samples from the co-housed ewes, which did not show clinical signs of disease and did not seroconvert.

### WSLV replication is associated with acute hepatitis and systemic metabolic dysfunction

Hepatic dysfunction was evidenced clinically by the appearance of jaundice, which contributed to higher clinical scores. To better characterize systemic and organ-specific effects during infection, we measured serum biochemical parameters (Fig 2). Aspartate aminotransferase (AST) activity increased upon infection, with the highest concentrations observed in severely ill animals (Fig 2A), which may indicate hepatocellular damage. Alterations in liver excretory function were further evidenced by increased levels of bilirubin and bile acids, consistent with the observed jaundice (Fig 2B, C).

**Fig 2.**
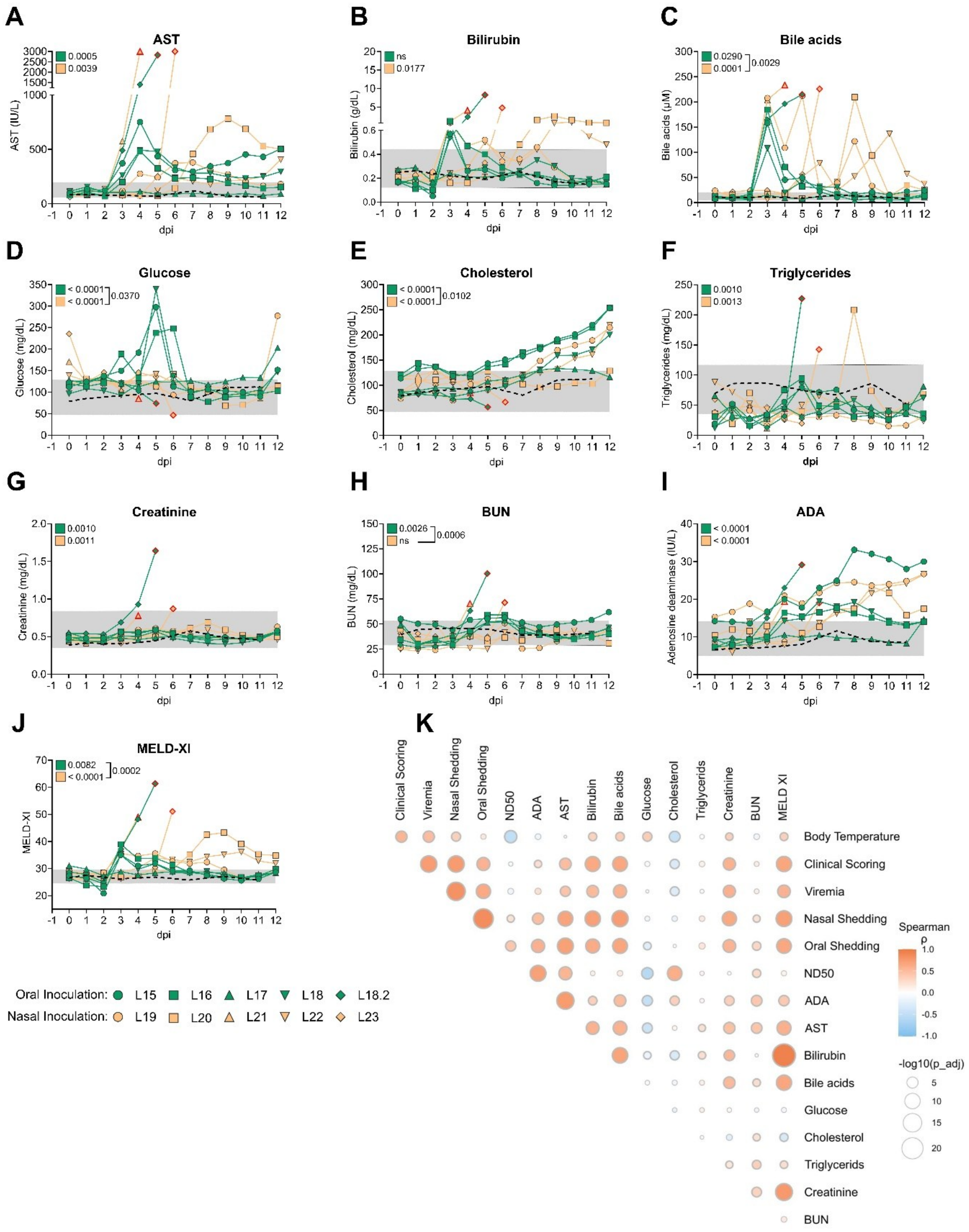
WSLV infection causes hepatic and renal dysfunction, which correlates with viral burden. Serum samples collected daily were inactivated with 1% v/v NP-40 and analyzed for biomarker concentrations, including (**A**) aspartate aminotransferase (AST), (**B**) bilirubin, (**C**) bile acids, (**D**) glucose, (**E**) cholesterol, (**F**) triglycerides, (**G**) creatinine, (**H**) blood urea nitrogen (BUN), and (**I**) adenosine deaminase (ADA). (**J**) Model for end-stage liver disease score without the International Normalized Ratio (MELD-XI). Reference baseline control values are from previously published measurements obtained using identical protocols [7]. The area between the maximum and minimum values of the baseline references are shown as gray shaded background, and the average value for each second day is shown with a dashed black line. Distinct symbols represent different animals within each group; severely ill animals are highlighted with a red bold symbol edge on the day they died or reached humane endpoints. Differences between groups were analyzed by one-way ANOVA with Tukey post hoc test for comparing the area under the curve (AUC). A p value lower than 0.05 was considered statistically significant, which in that case is indicated in each panel next to the group label indicating statistical significance compared to the baseline control, or next to the bar when comparing both inoculation routes. (**K**) Spearman’s correlation matrix between clinical (body temperature and clinical scoring), virological (viremia, nasal shedding, and oral shedding), humoral (ND_50_), and biochemical (ADA, AST, bilirubin, bile acids, cholesterol, triglycerides, BUN, creatinine, and glucose) parameters, and MELD-XI score; the color scale indicates positive (red) and negative (blue) correlations; a Spearman’s (Rho) ρ ≥ 0.40 was considered biologically relevant. Only statistically significant correlations are shown and indicated by the circle size, from smaller to bigger (-log10 (p adj): p ≤ 5; p ≤ 10; p ≤ 15; p ≤ 20).

Circulating metabolite concentrations were also altered. During the acute phase, serum glucose and cholesterol concentrations were increased, whereas triglyceride levels rose in severely ill lambs at the terminal phase (Fig 2D–F). These animals also presented simultaneous increased creatinine and blood urea nitrogen (BUN) levels, indicating a decrease in glomerular filtration rate and possible renal dysfunction (Fig 2G, H). All infected animals had elevated adenosine deaminase (ADA) levels, a marker of inflammation and lymphoid activation (Fig 2I). We calculated the MELD-XI risk score [model for end-stage liver disease score without the International Normalized Ratio (INR)], which integrates liver (bilirubin) and kidney (creatinine) function parameters [18], and higher scores were observed in severely ill animals (Fig 2J).

We performed a pairwise correlation analysis to relate virological parameters (viremia and shedding) with hepatic injury markers (AST, bilirubin, and bile acids) and kidney dysfunction (creatinine) (Fig 2K). Virological parameters showed a strong positive correlation with hepatic injury markers and creatinine, indicating multiorgan failure, which was also reflected by elevated MELD-XI scores. Additionally, ADA was positively correlated with viral shedding and hepatic injury (AST).

Postmortem examination revealed prominent macroscopic lesions in the three severely ill lambs, including widespread icterus, evidenced by yellow discoloration of serosal surfaces and adipose tissue. The liver of these animals exhibited multifocal to coalescing, irregular dark-red to brown areas intermingled with pale-yellow areas (Fig 3A). Other organs did not show relevant gross alterations. In contrast, gross pathology examinations of convalescent lambs were unremarkable and comparable to mock-infected lambs, except for L20 that presented with icterus and similar gross liver alterations as those in severely ill animals (Fig 3A).

**Fig 3.**
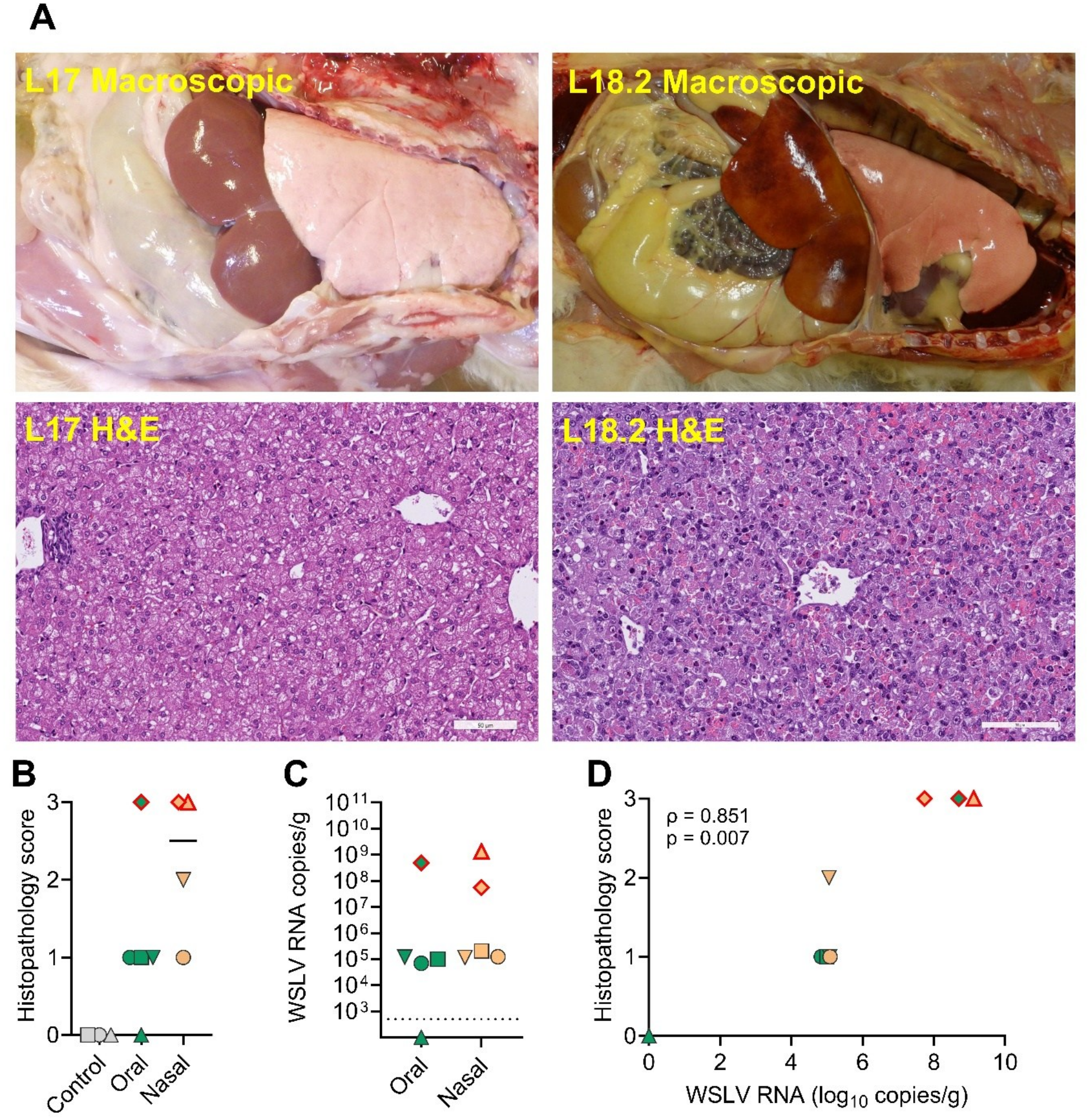
Hepatic viral load correlates with the severity of necrotizing hepatitis in WSLV-infected lambs. (**A**) Macroscopic and microscopic findings of a non-infected (orally inoculated) lamb (L17, left upper and lower images, respectively) and a severely ill WSLV-infected lamb with marked jaundice (L18.2, right upper and lower images, respectively); white scale bar: 90 µm. (**B**) Semiquantitative histopathology scores (0-3) for necrotizing hepatitis blindly determined by a board-certified pathologist. (**C**) Hepatic WSLV RNA levels, determined by RT-qPCR from liver tissues collected at necropsy following macroscopic examination. The absolute WSLV RNA levels are expressed as copies per gram of tissue. A dotted line indicates the LOD (500 RNA copies/g). (**D**) Spearman’s correlation analysis of hepatic histopathology score and RNA copies in livers from the lambs. Distinct symbols represent different animals within each group, severely ill animals are highlighted with a red bold symbol edge on the day they died or reached humane endpoints. A Spearman’s Rho (ρ) ≥ 0.40 was considered biologically relevant, and a p ≤ 0.05 was considered as statistically significant; specific ρ and p values are shown. No other statistical analysis was performed. L17 serves as the histological comparator.

The histological lesions in the liver of severely ill animals were characterized by generalized panlobular necrosis, with prominent loss of hepatic parenchymal architecture, accompanied by frequent karyorrhexis and karyolysis of the hepatocytes and infiltrating inflammatory cells (score 3). One lamb showed moderate lesions characterized by small, multifocal aggregates of necrotic hepatocytes accompanied by a moderate inflammatory infiltrate composed predominantly of mononuclear cells and fewer neutrophils (score 2). In four other lambs, only mild histological changes were observed, consisting primarily of scattered hypereosinophilic hepatocytes resembling Councilman bodies, with few scattered leukocytes, predominantly lymphocytes (score 1). The co-housed ewes, as well as the orally inoculated lamb without viremia (L17), did not show any histopathological alterations (score 0). The liver sample of the remaining lamb (L20) was lost, and histological evaluation was not possible. Hepatic viral RNA levels correlated strongly with histological lesion severity (ρ = 0.851, p = 0.007), and both values were the highest in non-surviving lambs (Fig 3B–D). Severely ill lambs also exhibited higher viral RNA loads in other organs at necropsy than convalescent animals; while viral RNA in the CNS and lymphoid organs was principally detected in severely ill lambs, the virus was still detected at relatively high levels in other visceral organs (spleen and kidney) of convalescent animals (S1 Fig).

A few histological lesions were detected in the kidney and brain. Three lambs (L15, L21 and L23) presented with moderate renal tubular degeneration, associated with elevated BUN levels at the time of euthanasia. One lamb (L22) showed few small, multifocal areas of gliosis in the thalamus, suggesting limited neurotropism. No significant changes were observed in the remaining animals and organs. No bacteria were observed within the parenchyma of any organ, including the liver. Overall, the liver appears as the main site of viral replication and pathology regardless of the route of infection.

### Recovery was associated with a shift to systemic adaptive immune responses

To characterize systemic immune responses to WSLV infection in lambs, we quantified a panel of cytokines and chemokines in serum (Fig 4A–F). In infected animals, 24 h after onset of viremia, we detected an early peak of type I interferon–α (IFN–α), together with increased interleukin–6 (IL–6), IL–10, and the chemokines CCL3, CCL4, and CXCL10 (Fig 4A–F). These responses decreased thereafter, except for CXCL10, which remained elevated until the end of the study (Fig 4A–F). Severely ill lambs tended to exhibit lower serum IFN–α levels than convalescent animals at comparable time points (Fig 4A).

**Fig 4.**
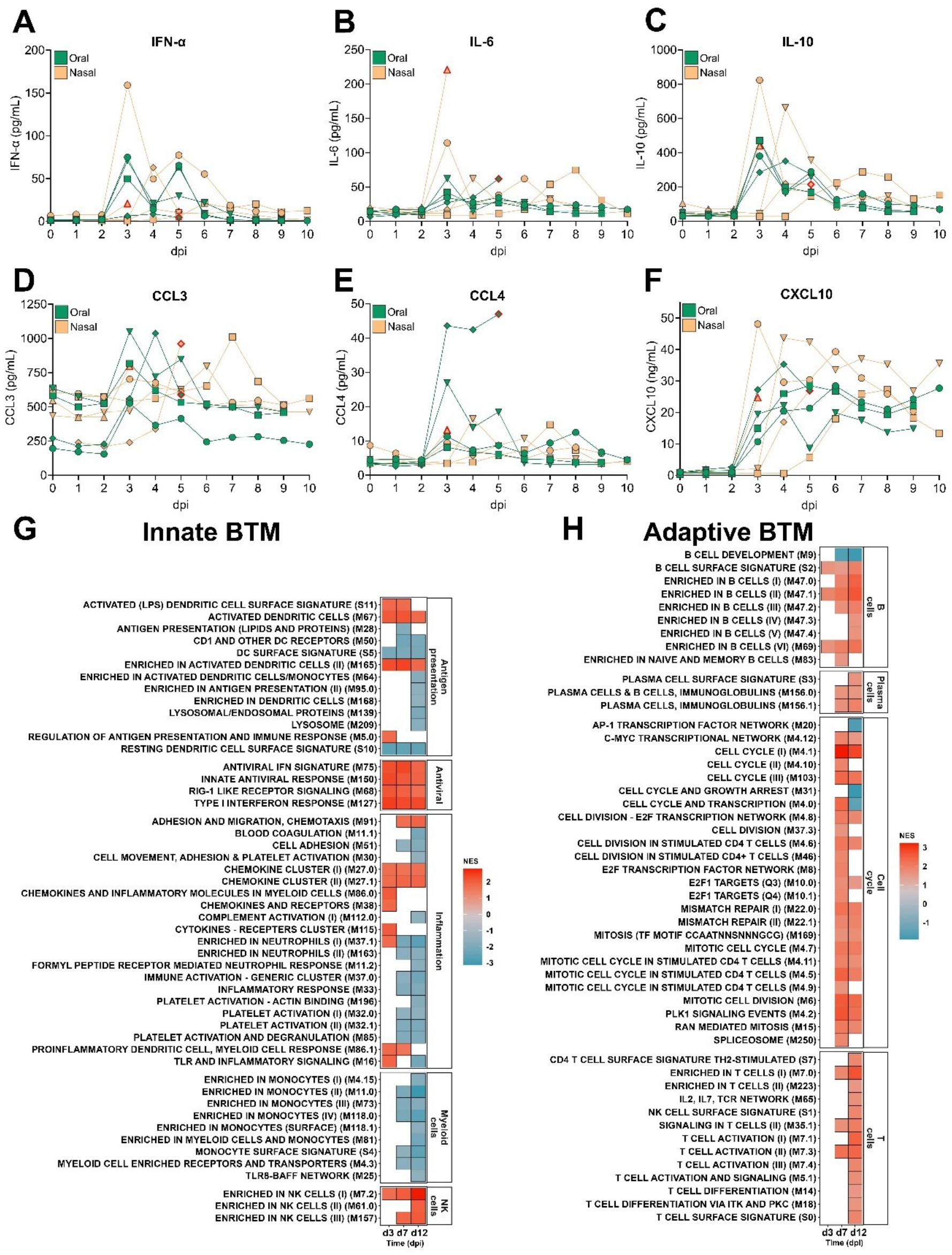
WSLV infection triggers an early innate immune response that transitions to adaptive immunity in blood. Protein concentrations in serum samples (0 to 10 dpi) from WSLV-infected lambs measured using MILLIPLEX® Ovine Cytokine/Chemokine multiplex assay for (**A**) IFN-α, (**B**) IL-6, (**C**) IL-10, (**D**) CCL3, (**E**) CCL4, and (**F**) CXCL10. Distinct symbols represent different animals within each group; severely ill animals are highlighted with a red bold symbol edge on the day they died or reached humane endpoints. (**G, H**) Whole white blood cells from WSLV-infected lambs were collected prior to infection (d0), and at day 3 (d3), 7 (d7) and 12 (d12) post-infection, and were then subjected to mRNA sequencing and analyzed by GSEA using sheep BTM gene sets. The heatmaps show the normalized enrichment scores (NES; red upregulated, blue downregulated) showing only statistically significant values (cut-off: q ≤ 0.05). The innate BTM gene sets (left y-axis labels) shown in (**G**) were further classified as “antigen presentation”, “antiviral”, “inflammation”, myeloid cells”, and “NK cells” (right y-axis label). The adaptive BTM shown in (**H**) were classified as “B cells”, “plasma cells”, “cell cycle”, and “T cells” (right y-axis label). In both panels (**G, H**) the time points after infection for each lamb (d3, n = 8; d7, n = 8; d12, n = 6) were compared to their corresponding uninfected basal reference sample (d0, n = 9).

Blood transcriptional module (BTM) analysis of whole-blood cell RNA-seq data from all infected animals further informed on systemic immune activation (Fig 4G, H). Relative to the immunological baseline at day 0, the response at 3 dpi was characterized by the activation of innate–related modules (Fig 4G). This included increased expression of antiviral response modules (M75, M150, M68, M127), of modules related to higher frequency of innate cells such as dendritic–cells (S11, M67, M165) or neutrophils (M37.1), and inflammation (M86, M86.1, M16) (Fig 4G). At 7 and 12 dpi, antiviral modules remained upregulated, whereas neutrophil (M37.1, M163, and M11.2) and other myeloid modules decreased, displaying a progressive increase of NK cell–related modules (M7.2, M61.0, M157) (Fig 4G).

In convalescent animals, the BTM profile related to adaptive immunity by 7 to 12 dpi. B cell, plasma cell, and T cell activation-related modules were upregulated in parallel with cell-cycle modules, together indicating active lymphocyte proliferation (Fig 4H). This transition coincided with clearance of viremia and high neutralizing antibody titers in convalescent animals. Severely ill lambs had to be euthanized or died before such responses were measurable. Gene set variation analysis (GSVA) of BTM was performed on longitudinal samples (S2 Fig), confirming the transition of innate to adaptive immune response in convalescent lambs. In contrast, severely ill animals showed heterogeneous transcriptional profiles, suggesting different mechanisms leading to poor outcomes. L23 failed to mount an innate response with unresponsive antiviral modules (M75, M150, M68, and M127) despite high viremia from 4 dpi and massive liver and kidney failure. The two remaining severely ill animals (L18.2, L21) developed a rapid onset of disease with very high viremia at 2-4 dpi, and the transcriptomic data were dominated by inflammation and myeloid cell responses. Additionally, in severely ill animals, NK cell- (M7.2, M61.0, and M157) and adaptive response-related modules (including B cell and plasma cell signatures) were not prominently expressed before reaching humane endpoints indicating different and lower cellular responses when compared with convalescent animals.

### WSLV liver pathology is associated with metabolic dysregulation and outcome-dependent immune profiles

Given the association between hepatitis and disease severity, we next examined liver transcriptomic profiles of convalescent and severely ill animals relative to healthy controls (Fig 5). It should be noted that severely ill lambs were sampled at peak viremia (4-6 dpi) while convalescent animals were sampled during the resolution of the infection (12 dpi), meaning that differences between groups reflect both disease severity and infection stage. All WSLV-infected lambs showed a robust antiviral response, dominated by IFN-signaling modules (M75, M150, M68, and M127) (Fig 5A). However, many BTM were differently regulated depending on disease state. In convalescent lambs, NK cells (M7.2, M61.0, and M61.2), T cells (such as M7.0, M7.1, M5.1, and M18), and cell proliferation modules (M103, M169, M4.11, and M4.5) were predominantly upregulated (Fig 5 A,B). In contrast, in livers with severe hepatitis (n = 2, L18.2, and L23; L21 low RNA quality), more inflammation-linked modules were upregulated such as enrichment and activation of dendritic cells (M119, M64, M168, and S10), monocytes (M4.15, M73, M118.0, M118.1, and S4), neutrophils (M37.1 and M132), and modules related to their recruitment (M91, M51, M86.1, and M4.3). Platelet activation (M32.1 and M32.2) and coagulation (M11.1) modules were also more prominently upregulated in severely ill lambs (Fig 5A).

**Fig 5.**
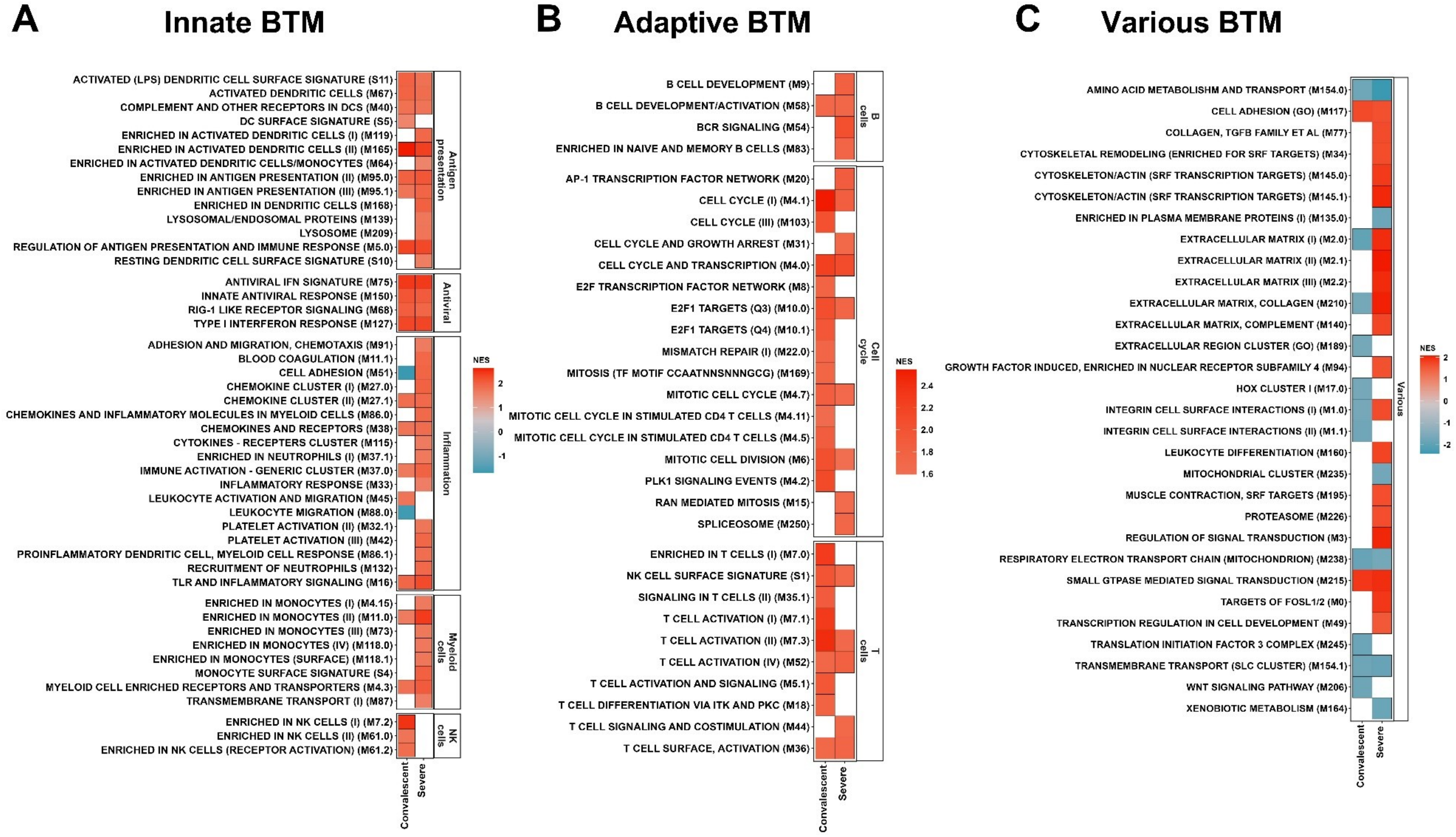
Hepatic immune activation and metabolic suppression during WSLV infection. Liver samples were collected immediately after euthanasia from WSLV-infected and non-infected control animals and then subjected to mRNA sequencing and analyzed by GSEA using sheep BTM gene sets. The heatmaps show the normalized enrichment scores (NES; red upregulated, blue downregulated) showing only statistically significant values (cut-off: q ≤ 0.05). The innate BTM gene sets (left y-axis labels) shown in (**A**) were further classified as “antigen presentation”, “antiviral”, “inflammation”, “myeloid cells”, and “NK cells” (right y-axis label). The adaptive BTM shown in (**B**) were classified as “B cells”, “cell cycle”, and “T cells” (right y-axis label). The BTM shown in (**C**) were labelled as “various” (right y-axis label) as it involves different gene sets related to different cell processes such as metabolism and cell remodeling. Transcriptomic levels in livers from convalescent (n = 6) and severely ill (n =2) lambs were compared with those of livers from control animals (n = 3) that served as a baseline. The L21 liver was autolytic when collected at necropsy, resulting in very low RNA quality, and was therefore excluded from further transcriptomic analyses.

WSLV-induced hepatitis was associated with a downregulation of metabolism-related modules, including mitochondrial activity (M238) and xenobiotic (M164) and amino acid metabolism (M154.0), which was more pronounced in severe cases and coincided with altered concentrations of circulating metabolites (such as glucose, cholesterol, and triglycerides) (Fig 5C). Furthermore, cases of severe hepatitis displayed upregulated modules of extracellular matrix remodeling (M2.0, M2.1, M2.2, M210, M140, and M189) and cytoskeletal (M34, M145.0, and M145.1) and integrin signaling (M1.0), consistent with extensive hepatic injury (Fig 5C). The hepatic transcriptomic profile reflected in the BTM analysis was further confirmed by Biological Processes and Reactome pathway and ontology analyses (Fig 6). While antiviral-related response gene families were upregulated in both severity-dependent groups, the number of upregulated genes was higher in livers from severely ill animals. Strikingly, the “neutrophil degranulation” pathway in the Reactome presented the highest number of upregulated genes in all animal groups, indicating a neutrophil-dominated immune response in liver during WSLV infection regardless of disease severity (Fig 6 C,E). Severely ill livers also showed increased regulation of genes related to inflammation, tissue remodeling, and phagocytosis pathways (Fig 6 E), whereas pathways related to metabolism were severely downregulated (Fig 6F), indicating a prominent involvement of neutrophils during the acute phase of hepatic WSLV infection associated with inflammation and metabolic impairment.

**Fig 6.**
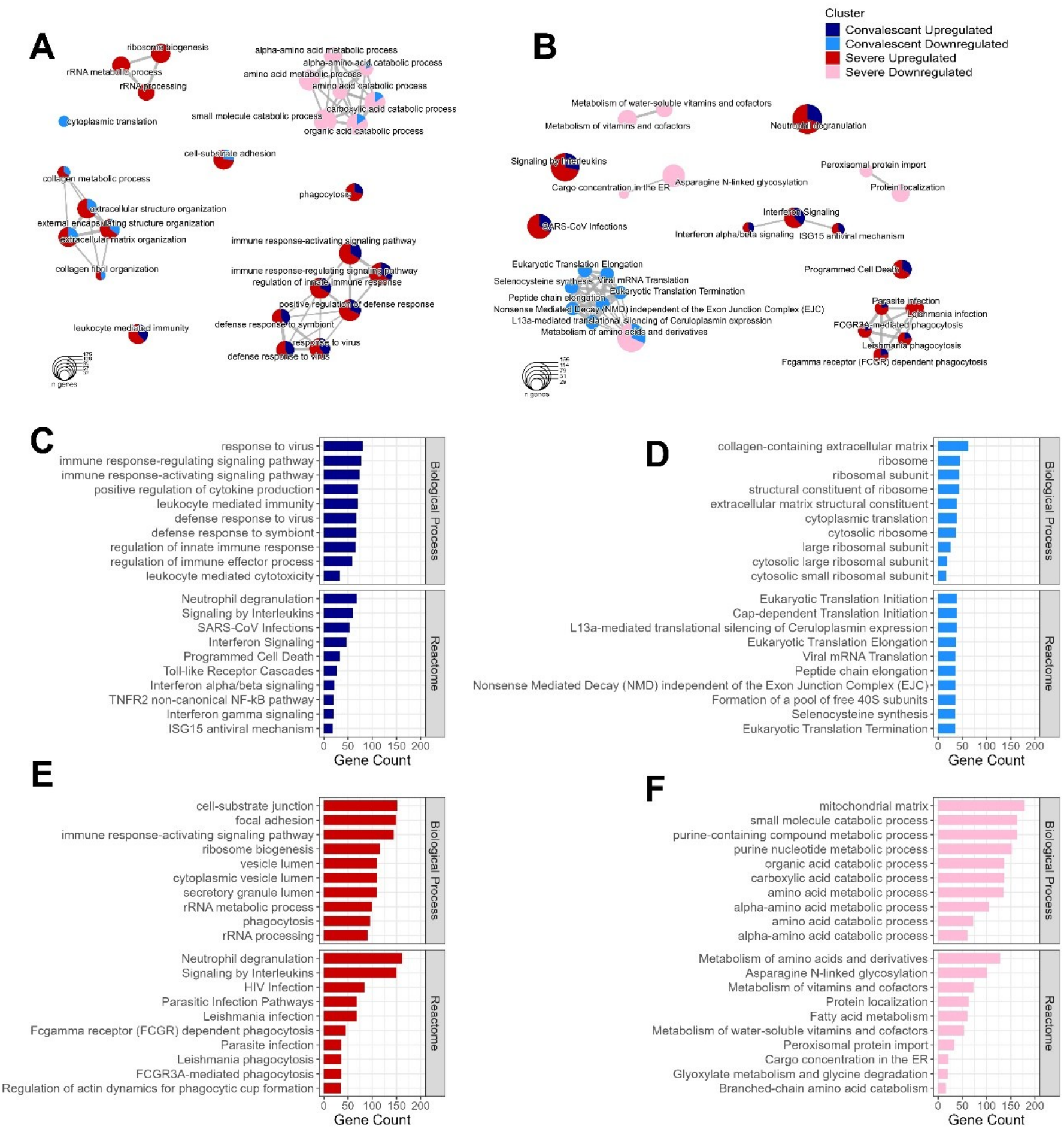
Hepatic gene set enrichment Ontology analysis. Gene ontology terms were significantly enriched (padj ≤ 0.05) in (**A**) Biological Processes (BP), and (**B**) Reactome pathways. The top 10 enriched pathways for BP and Reactome that are upregulated (dark blue) or downregulated (light blue) in convalescent lambs (**C** and **D**, respectively) and upregulated (red) or downregulated (pink) in severely ill animals (**E** and **F**, respectively) are shown.

### Severe hepatitis reveals neutrophil-associated inflammatory signatures

Principal component analysis (PCA) of hepatic transcriptomes separated healthy and convalescent from severely ill animals into three non-overlapping clusters, confirming disease severity as primary axis of hepatic transcriptomic identity (Fig 7A).

**Fig 7.**
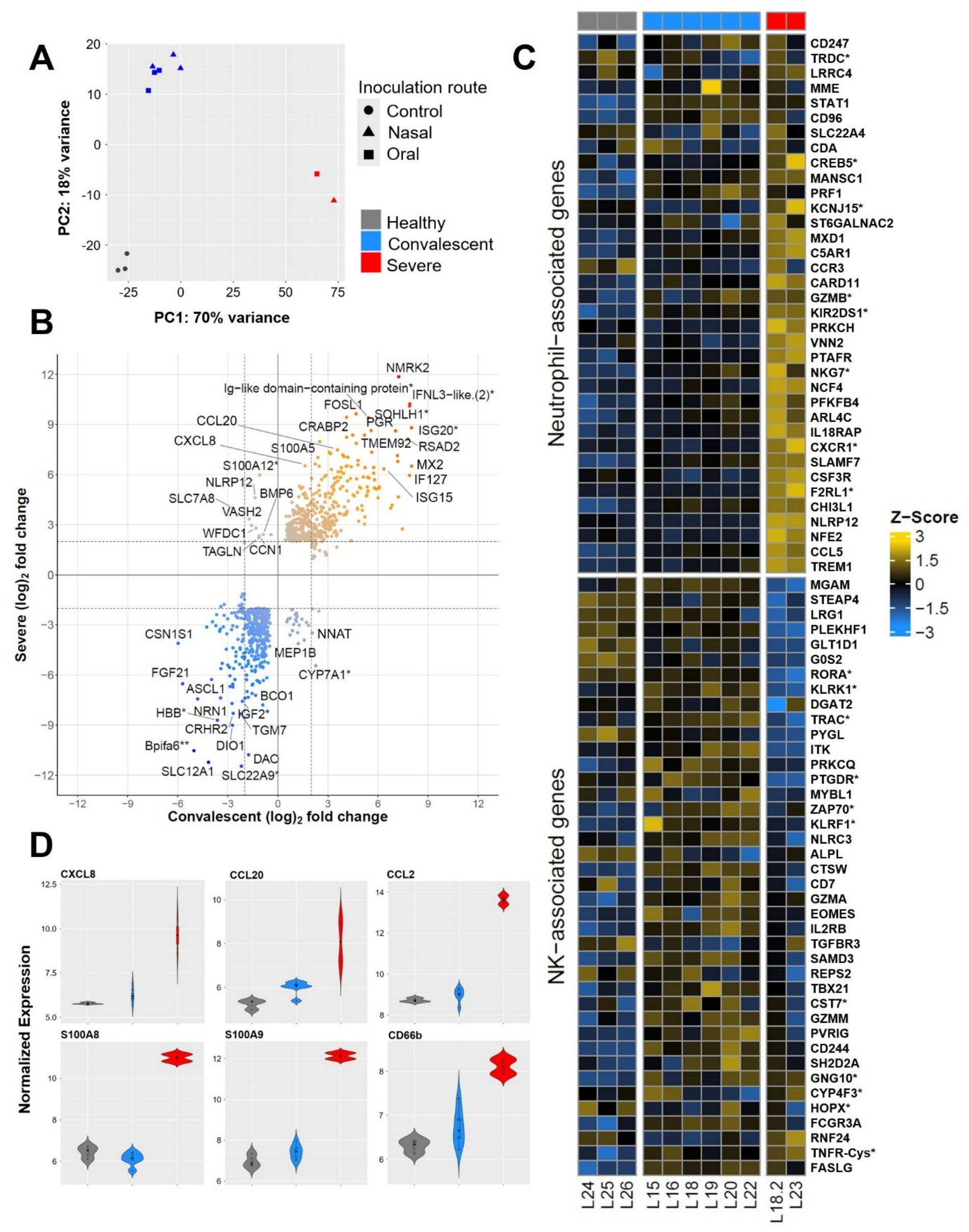
Hepatic neutrophil and NK cell signatures in convalescent and severely ill lambs. Liver samples were collected immediately after euthanasia from WSLV-infected and non-infected control animals, then subjected to mRNA sequencing. (**A**) Principal Component Analysis (PCA) of the general hepatic transcriptome profiles of the control (circle shape), nasally (triangle shape), and orally (square shape) inoculated groups, indicating the severity of disease by a color-code, gray (healthy), convalescent (blue), and severely (red). (**B**) Quadrant differential expression plot of shared and opposite liver gene regulation between convalescent and severely ill lambs, showing log2 fold change values of statistically significant (adjusted p ≤ 0.05) expressed genes that are commonly upregulated (upper-right quadrant), upregulated in severely ill lambs while downregulated in convalescent animals (upper-left quadrant), commonly down-regulated genes (lower-left quadrant), or downregulated in severely ill and upregulated in convalescent animals (lower-right quadrant). (**C**) The heatmaps show Z-score normalized expression of neutrophil- and NK cells-associated genes as listed in the BTM clusters across individual lambs grouped as control (n = 3), convalescent (n = 6), and severely ill (n = 2); Z-scores of 0 (black) indicates the mean expression in all samples, positive values (in yellow) indicate higher expression than the mean, and negative values (in blue) indicate lower expression than the mean. The asterisks indicate inferred/unannotated sheep orthologs (**D**) Violin plots showing normalized liver expression of selected neutrophil–associated genes (CXCL8, CCL20, CCL2, S100A8, S100A9, and CD66b) in control (gray), convalescent (blue), and severely ill lambs (red). The transcriptomic control animals are the mock group L24–L26.

While infected livers shared an antiviral baseline with multiple upregulated ISG genes (including MX2, IFI27, ISG15, or ISG20, among others), the comparative analysis identified some outcome-specific differences (Fig 7B). CXCL8 and S100A12, two markers of neutrophil recruitment and activation, were expressed at higher levels in severely ill lambs. High levels of S100A12 and NLRP12, which are abundantly expressed cytosolic proteins in neutrophils, further support a massive recruitment of neutrophils in the liver of severely ill lambs. On the other hand, convalescent animals showed higher gene expression related to metabolic homeostasis (CYP7A1). Soluble carrier (SLC) transporter genes were downregulated in all infected livers.

Neutrophil associated genes were prominent in WSLV hepatic immune response, especially during the acute phase, whereas NK cell-related BTM overexpression was characteristic of convalescent livers. A comparison of the gene expression within neutrophil- and NK cell-related BTM shows an innate immune cell landscape separated by outcome (Fig 7C). While neutrophil-associated genes dominated in the liver of severely ill lambs, NK cell-associated genes were most prominent in convalescent animals. Further targeted gene expression analysis highlighted a strong upregulation of chemokines recruiting neutrophils (CXCL8), Th17 cells (CCL20), and monocytes (CCL2) in livers from severely ill lambs. High levels of neutrophil-specific cytosolic (S100A8 and S100A9) and surface (CD66b) markers also indicate neutrophil recruitment in severe acute Wesselsbron disease (Fig 7D).

### Neutrophil infiltration is associated with hepatic injury and viral burden

Myeloperoxidase (MPO) is a neutrophil-associated protein that is synthesized primarily during neutrophil maturation in the bone marrow and stored in azurophilic granules of mature neutrophils. MPO can be released extracellularly upon neutrophil degranulation, during neutrophil extracellular traps (NETs) formation, or following neutrophilic cell death. MPO was quantified by immunohistochemical labeling and whole-slide digital image analysis of liver sections (Fig 8). While healthy and convalescent livers showed sparse MPO^+^ cells scattered individually or in small groups within the hepatic parenchyma, severe hepatitis was characterized by abundant MPO immunopositivity, including prominent intracellular staining in neutrophils, cell debris as well as extracellularly in areas of necrosis (Fig 8A). Digital quantification confirmed a significantly higher percentage of MPO^+^ liver area in severely ill lambs compared with the other animals (Fig 8B). Furthermore, serum soluble MPO rose after onset of viremia in all infected lambs and peaked in two of the severely ill lambs on the day of euthanasia (Fig 8C), indicating active neutrophil degranulation during acute infection. Hepatic MPO^+^ area correlated positively with hepatic viral load (ρ = 0.75, p = 0.025) and injury severity (ρ = 0.896, p = 0.003) (Fig 8D,E). These data support an association between hepatic neutrophil accumulation, viral burden, and lesion severity during WSLV infection.

**Fig 8.**
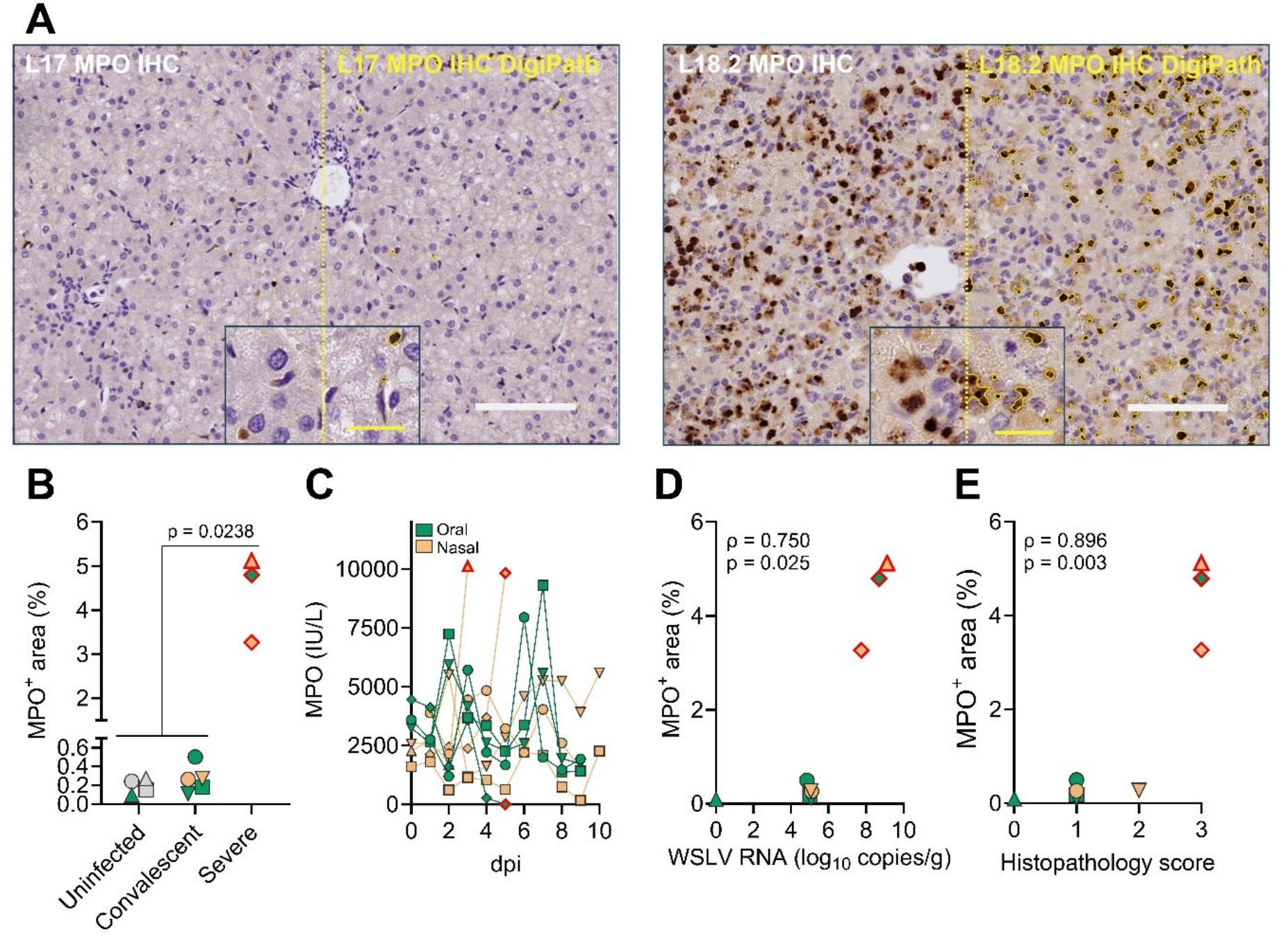
Neutrophil-associated MPO accumulation in the liver and serum during WSLV infection. (**A**) Representative liver histological images showing MPO immunohistochemistry (IHC) from a non-infected, orally inoculated lamb (L17, left) and a severely ill animal (right, L18.2); the right half of each image includes yellow digital labels outlining MPO^+^ staining. White scale bar: 90 µm. Insets show higher magnification views of each corresponding image showing MPO^+^ staining and its digital outline in more detail. Yellow scale bar: 25 µm. (**B**) MPO^+^ area, expressed as the percentage (%) of the total MPO^+^ area relative to the total hepatic area analyzed. Differences between MPO^+^ area (%) between severely ill lambs and the remaining animals was calculated using a Mann–Whitney U test. A p ≤ 0.05 was considered statistically significant. (**C**) Soluble MPO concentration (IU/L) in serum samples from WSLV-infected lambs collected between 0 and 10 dpi. (**D**) Spearman’s correlation between MPO^+^ area (%) and viral RNA copies per gram of liver. (**E**) Spearman’s correlation between MPO^+^ area (%) and hepatic pathology score. Distinct symbols represent different animals within each group. Severely ill animals are highlighted with a bold red symbol outline on the day of death or when they reached the humane endpoint. A Spearman’s Rho (ρ) ≥ 0.40 was considered biologically relevant, and a p ≤ 0.05 was considered as statistically significant; specific ρ and p values are shown. L17 serves as the histological/IHC comparator.

## Discussion

This study confirms that WSLV can infect hosts via mucosal routes in the absence of mosquito vectors, as we previously described [2, 7]. Notably, the nasal route resulted in more efficient infection of lambs than the oral route, despite a 31.6-fold lower inoculation dose, suggesting that nasal exposure may favor viral establishment and implicating the nasal mucosa in early infection. Indeed, other orthoflaviviruses have shown to efficiently infect human and porcine nasal epithelial cells under *in vitro* conditions [19, 20]. *In vivo*, this mucosal transmission route is also observed in YFV and other orthoflaviviruses, including JEV, DENV, ZIKV, West Nile virus, Bagaza virus, Tembusu virus, and tick-borne encephalitis virus [21–30]. In this study we did not find evidence of WSLV transmission from infected lambs to co-housed animals, which may reflect ovine social behavior (no sustained snout-to-snout contact), or age-related differences related to cell susceptibility to the infection or more mature immune system that control local infection preventing its systemic dissemination. Nevertheless, the viral shedding in lambs persisted beyond the period of viremia, which is a One Health concern for individuals handling infected animals or contaminated biological samples [2].

Severely ill lambs were 4-7 days of age at inoculation, whereas older lambs (9-11 days old) predominantly recovered, suggesting that disease severity is age-dependent; however, some of the younger animals (5 and 7 days old at inoculation) recovered also. Elevated levels of AST, bilirubin, creatinine, and BUN were associated with disease severity, consistent with findings reported in severe human YF [23, 31–34]. Similarly, higher MELD-XI scores were associated with greater disease severity, reflecting the combined hepatic and renal dysfunction described in human YF [31, 35]. The one-third mortality rate observed in WSLV-infected lambs was comparable to that reported in natural outbreaks [2, 17] and in human YF [12]. Regardless of disease severity, WSLV showed greater tropism for the liver; animals with severe illness had higher hepatic viral load and more extensive tissue injury, whereas convalescent animals had lower viral RNA levels and milder lesions, reflecting different stages of infection. This parallels the clinical spectrum of human YF, in which viral burden is associated with clinical manifestations and liver failure [36–38], indicating that the WSLV infected lamb represents a valuable model for orthoflavivirus-induced hepatitis.

Also, the innate immune responses observed underline similarities between WSLV disease in sheep and YF in humans. Systemic IFN-α levels peaked early but remained low in severely ill lambs, indicating a suboptimal antiviral response like that observed in uncontrolled YFV infection [39, 40]. The early chemokine burst (CCL3, CCL4) suggested recruitment of myeloid and lymphoid cells [41–44], while sustained CXCL10 secretion indicated persistent effector T cell trafficking, which is also observed during the sepsis-like cytokine storm in fatal human YF cases [45–47]. Antiviral modules remained highly activated throughout infection despite transient IFN-α levels, implying ongoing WSLV replication in liver as shown previously [7]. The persistent hepatic infection may induce the production of IFN-β and IFN-λ by macrophages and hepatocytes, thereby contributing to the sustained antiviral signature detected by modules analysis [48–50].

Hematoxylin-eosin staining of WSLV-infected livers revealed a predominant mononuclear infiltration with few visible neutrophils, even in livers from severely ill lambs. However, we found high MPO staining intensity and a strongly elevated neutrophil transcriptomic signature. In addition, increased CXCL8 expression in the liver supported neutrophil chemoattraction. These findings suggest that conventional histopathology may underestimate neutrophils’ contribution to hepatocellular damage. Indeed, an early description of the hepatic lesions found in WSLV-infected sheep documented neutrophil infiltration and karyorrhexis in the liver, with activated Kupffer cells phagocytosing neutrophil debris and signs of neutrophil degranulation [51]. These findings identified neutrophil involvement in WSLV hepatopathology, but IHC and transcriptomics now provide quantitative and mechanistic depth on the role of these cells during WSLV disease. Interestingly, human YF livers show mononuclear-dominated infiltrates and increased blood neutrophil counts in patients with poor prognosis [33, 52, 53]. The diffuse MPO staining pattern in the livers of WSLV-infected lambs indicated neutrophil degranulation, which was supported by the observed enrichment of the neutrophil degranulation Reactome pathway. Additionally, serum MPO levels further support sustained neutrophil-driven inflammation. Although MPO has been described as present in Kupffer cells [54], more recent combined immunohistochemical and molecular analyses show that hepatic MPO derives exclusively from recruited neutrophils [55]. Severely affected livers showed downregulated mitochondrial activity and upregulated extracellular matrix remodeling, indicative of active tissue restructuration as seen in acute fibrosing viral hepatitis [56–58]. Importantly, the liver neutrophil involvement in severe cases correlated with high viral loads, hepatic injury, and MELD-XI scores. This suggests a link between uncontrolled WSLV replication, neutrophil involvement, and liver injury, as observed in severe human YF and other acute viral hepatitis diseases, where inflammatory cell-driven tissue damage appears to exacerbate initial injury [33, 35, 59, 60]. Future studies are required to address the role of neutrophils to tissue injury, tissue repair, and antiviral responses during orthoflavivirus hepatotropic virus infections.

In convalescent animals, a clear transition from innate to adaptive immunity was observed, with robust activation of B, T, and plasma cells by 7 days post-infection and strong neutralizing antibody responses, as well as prominent T cell activity by 12 days post-infection, paralleling responses to YFV infection and 17D vaccination [61–63]. However, severely ill lambs presented features of immune dysregulation, including pronounced myeloid activation, poor adaptive immunity, and low neutralizing antibody levels as observed with YF [38, 46, 64]. The transcriptomic hepatic analysis indicated a predominance of NK cell- and T cell-related modules in convalescent livers supporting a protective role of these cells as previously identified [10]. This would be in analogy with convalescent YFV infection and vaccination, which are characterized by coordinated NK cell activation and robust adaptive immunity [61–63, 65, 66].

The limited number of animals in the severe hepatitis group is the main study limitation; however, limited group size is a constraint imposed by large-animal orthoflavivirus infection experiments under BSL-3 [7, 29]. The possible involvement of NK and T cells is based on transcriptomic data and needs confirmation with cellular and functional assays. Additionally, the 12-day study duration limits evaluation of the immune response to the latest stages of convalescence. Despite these limitations, the model successfully recapitulates key features of severe orthoflavivirus-induced hepatitis.

In summary, the present study demonstrates that lambs are highly susceptible to mucosal WSLV infection via both oral and nasal routes and that the resulting disease recapitulates key features of human YF hepatitis. While the mucosal route of infection is particularly relevant for transmission via milk [7], our findings also suggest that contact-mediated transmission may also be possible. These findings are of high importance for WSLV in sheep and potentially other ruminants. Given the potential for transmission to humans through contact with infected animals or consumption of contaminated milk and milk products, follow-up epidemiological studies are urgently required. The viscerotropic nature of WSLV differentiates it from neurotropic orthoflaviviruses, thereby establishing its suitability as a surrogate for studying visceral viral disease [67, 68]. Indeed, our clinical, biochemical, histological, and transcriptomic data support the potential of WSLV induced liver disease as a model for YFV pathogenesis, complementing existing rodent and NHP models.

## Materials and Methods

### Ethics statement

Animal experiments in lambs (*Ovis orientalis aries*, Skudde breed) were performed in the animal biosafety level 4 (ABSL4/BSL-4Ag), insect-free containment facilities of the Institute of Virology and Immunology (IVI in Mittelhäusern, Switzerland). All in vivo studies were in strict compliance with the Animal Welfare Act (TSchG SR 455), the Animal Welfare Ordinance (TSchV SR 455.1), and the Animal Experimentation Ordinance (TVV SR 455.163) of Switzerland, and followed good animal practice as defined by European regulations. The committee on animal experiments of the canton of Bern, Switzerland, reviewed the experiments, and the cantonal veterinary authority (Amt für Landwirtschaft und Natur LANAT, Veterinärdienst VeD, Bern, Switzerland) approved the studies under the authorization number BE69/2022. This study is reported in accordance with the ARRIVE guidelines 2.0 (S1 Checklist).

### Virus and cells

In this study, we utilized the recombinant SA999 (rSA999) clade I WSLV strain, produced by reverse genetics using TAR cloning as previously described [7]. For viral propagation and titrations, we used the *Aedes albopictus* C6/36 cells (CRL-1660; ATCC, Manassas, VA, USA) cultured in minimum essential medium (MEM; Gibco, LifeTechnologies, Zug, Switzerland) supplemented with 100 mM sodium pyruvate (Gibco), non-essential amino acids, and 10% or 2% fetal bovine serum (FBS; Serana, Pessin, Germany) (v/v) for cell growth or virus propagation, respectively. For serological determinations of neutralizing antibodies, Vero cells (ATCC; CCL-81) were cultured in Dulbecco’s modified Eagle’s medium (DMEM; Gibco) supplemented with non-essential amino acids (MEM NEAA; Gibco), 10% FBS (v/v) for cell growth, or 2% FBS (v/v) for virus propagation and neutralizing assays. Cells were kept at either 37°C (Vero) or 28°C (C6/36) in a 5% CO_2_ atmosphere. Virus stocks were passed 3 times in respective cell lines before use. Then, viral stocks were titrated by serial tenfold dilutions on C6/36 or Vero cells, depending on the cell type in which the rSA999 was propagated [7]. Viral stocks produced in C6/36 cells were calculated using the Reed and Muench method and expressed as 50% tissue culture infective dose per ml (TCID_50_/ml). For plaque assays, Vero infection medium was also supplemented with 1% methylcellulose, then in the well with the higher dilution factor, viral plaques were counted, allowing the determination of the viral titer in plaque-forming units per ml (PFU/ml).

### Animal experimentation

A total of 22 Skudde sheep bred at the IVI in Mittelhäusern were included in this study. As for the studies published previously, the group size was calculated assuming that WSLV RNA would be detected in 90% of the inoculated animals with a power of 0.8, a standard error below 40%, and assuming an error of 0.05, which requires n = 5 animals/group [7]. Ewes were bred by natural mating, and lambs for viral inoculation groups were assigned to groups sequentially as they were born rather than by a formal randomisation procedure. Group allocation was therefore determined by lambing order. Blinding was not feasible during the in vivo phase, as group allocation was defined by the inoculation route and a single veterinarian (OGN) performed the inoculations, daily clinical scoring, and sampling. Accordingly, five lambs and their respective mothers were assigned to each of the inoculation route groups and allocated in separate stables of the IVI ABSL4 facility. The mock control group consisted of 3 lambs and respective mothers that were kept outside the ABSL4 facility. The infection experiments were performed under BSL3 conditions. The oral inoculation group was composed of four lactating ewes (n = 4) with their five lambs in total (n = 5), while the nasal inoculation group had an equal number of animals for ewes (n = 5) and lambs (n = 5). The animals of both inoculation groups, lactating ewes and their lambs, were moved to their respective separate ABSL4 stables to acclimate for at least 3 days prior to inoculation. Uninfected neonatal lambs (n = 3) were kept in a separate stable with their respective mothers. The ewes of this control group were not inoculated nor sampled, therefore were not part of the study. The uninfected lambs were used as controls for histopathological and transcriptomic analyses performed in this study. Operational constraints prevented parallel control sampling in the current experiment. For inoculated groups, identical experimental protocols and sampling procedures were implemented as in our previous work [7]. The control references for the clinical, virological, and biochemical parameters in Figs 1 and 2 were derived from previously published baseline levels [7]. Details about the age, origin, and lambing history of the ewes and inoculation day relative to birth of the lambs are detailed in S1 Table. The oral and nasal inoculation doses were determined based on the viral RNA levels detected in milk or nasal swabs respectively, of rSA999-infected ewes in our previous study [7]. Prior to inoculation early in the morning, lambs were separated from their mothers for 30 minutes before switching on the pen lights. Then, the oral inoculation group received 10^6.5^ TCID_50_/animal of rSA999 in 5 ml of sheep milk, while the nasal inoculation group was inoculated intranasally with the same viral strain at 10^5^ TCID_50_/animal in 2 ml (1 ml per nostril) of MEM using a specific intranasal mucosal atomization device (LMA® MAD NASAL™; Teleflex LLC, Morrisville, NC, USA). The lambs of the mock group were inoculated intranasally with 2 ml of MEM cell culture supernatant (Fig 1A). The ewes of the virus-infected lambs acted as sentinel animals to assess horizontal viral transmission from the lambs. During the experiment, daily clinical evaluation was performed for all the animals by the same veterinarian and included weighing, measurement of body temperature, and assessment of awareness, appetite, defecation, breathing, gait, and neurological signs. Clinical scoring and criteria for discontinuation are detailed in S2 Table. Starting one day prior to inoculation, nasal, and oral swabs (FLOQSwabs; COPAN, Ruwag, Bettlach, Switzerland) were collected daily from all animals in both virus-inoculated groups. Additionally, milk from ewes was also collected daily. Blood was collected using Serum-Gel and EDTA K3E Monovette® syringes (Sarstedt, Sevelen, Switzerland) for serum and white blood cells (WBC) preparation, respectively. Serum was collected daily while WBC were isolated at days 0, 3, and 7 post-infection and at euthanasia. Blood samples and nasal swabs were collected alternatingly from the left and right sides. The swabs were soaked immediately in 750 μl of RA1 lysis buffer (Macherey-Nagel AG, Oensingen, Switzerland) containing 1% β-Mercaptoethanol (ThermoFisher Scientific, Fisher Scientific, Zug, Switzerland) and frozen at - 70°C until further analysis. At 12 days post-infection, sheep were put under deep narcosis with overdoses of xylazine and ketamine, and following absence of eyelid reflexes, the animals were euthanized by exsanguination, during which terminal blood was collected. Organ samples (3–5 mm3) were collected immediately after euthanasia into 1.5 ml tubes (Sarstedt) containing 750 μl of lysis buffer RA1 supplemented with 1% β-Mercaptoethanol. The organs included olfactory bulb, cortex, thalamus, cerebellum, tonsil, mandibular and inguinal lymph nodes, spleen, kidney, liver, mammary gland (ewes only), and thymus (lambs only). Similarly, an extra piece of liver was collected into a 1.5 ml tube containing 750 μl of TRIzol (Invitrogen; Fisher Scientific) for RNA sequencing. Thereafter, organs were homogenized using a BulletBlender (Next Advanced Inc, Troy, NY, USA), weighed, and frozen at -70°C.

### Virological analysis

Viral quantification was assessed by reverse transcription quantitative polymerase chain reaction (RT-qPCR) as previously described [7]. Briefly, RNA was extracted from 200 μl of each sample (serum, milk, RA1 buffer from swabs, or RA1 buffer from centrifuged lysed organs) using the NucleoMag VET kit (Macherey-Nagel) and the extraction Kingfisher Flex robot (ThermoFisher Scientific). Thereafter, the viral RNA was amplified by using the AgPath-ID One-Step RT-PCR kit (Applied Biosystems; ThermoFisher Scientific) with primers and a fluorescent probe targeting the highly conserved WSLV 3’-UTR region (forward: 5’-TTACCGCGCACGGTGGGAAA-3’; reverse: 5’-CCCGCCCTGCATTCAAGCAA-3’; probe: 5’-FAM-CCCTCCCGAGCACACATAGCGGACC-BQH1-3’). Each RT-qPCR run included samples, negative control, and standards in duplicate. The viral equivalents were calculated based on the standard curve tenfold dilutions (5 x10^4^, 5 x10^3^, 5 x10^2^, 5 x10, and 5 copies per reaction) of the *Not*I linearized pCR4-TOPO TA plasmid containing the cloned 162 bp WSLV amplicon. All RT-qPCR and subsequent calculations were made using the QuantStudio 5 Real-Time PCR system (ThermoFisher Scientific).

Viral titers were determined on C6/36 cells as previously described [7] by tenfold dilution of the sample, and after 72 h incubation at 28°C and 5% CO_2_ atmosphere, cells were fixed with 4% formalin solution, and WSLV-infected cells were stained by immunoperoxidase monolayer assay (IPMA) staining using the anti-Flavivirus E monoclonal antibody 4G2 (hybridoma in house produced antibody; ATCC, HB-112). As above, viral titers were calculated using the Reed and Muench method and expressed as TCID_50_/ml.

### Antibody Responses

After heat inactivation of sera samples at 56°C for 30 minutes, anti-WSLV neutralizing antibodies were determined by viral serum neutralization assay (VSNT) as previously described [7]. Briefly, starting at 1:10 dilution (v:v; sample:medium), sera were twofold serially diluted in Vero cell infection medium supplemented with 2% FBS, then 200 PFU/well of WSLV rSA999 strain were added to the diluted sera samples for a total volume of 200 μl. After 1h incubation at 37°C, 100 μl of the serum-virus mixture was added to confluent Vero cells in 96-well plates and incubated for another 72h. Then, after removing supernatant and fixing the cells with 4% formalin solution for 10 minutes at room temperature, infected cells were immunolabeled by IPMA staining as described above. Neutralizing antibody titers were determined using the Spearman-Kaerber formula after defining the dilution factor at which a 50% reduction in E protein staining relative to the negative control, was detected, and expressed as the 50% neutralization dose (ND_50_) [7].

### Serum biochemistry analytes

Prior to sample exportation from the ABSL4 facility of the IVI, serum aliquots were thawed and treated with Nonidet P-40 (NP-40 at 1% v/v; ThermoFisher Scientific) and incubated for 1 h at room temperature for virus inactivation [7, 69]. Then samples were frozen and stored at -80°C and then shipped in dry ice to the Interdisciplinary Laboratory of Clinical Analysis (Interlab-UMU) of the University of Murcia (Spain). Aspartate amino transferase (AST), bilirubin, bile acids, glucose, cholesterol, triglycerides, creatinine, blood urea nitrogen (BUN), and soluble MPO were measured using commercial kits (Beckman Coulter, Brea, CA, USA). Adenosine deaminase (ADA) was determined by spectrophotometry using a commercial kit (Adenosine Deaminase Assay Kit, Diazyme Laboratories, Poway, CA, USA) validated for use in an automated analyzer [70]. All lamb sera samples were analyzed on an automated biochemical analyzer Olympus AU400 (Olympus Diagnostica GmbH, Ennis Ireland).

To measure the severity of the multi-organ failure, we calculated the MELD-XI score (model for end-stage liver disease score without the International Normalized Ratio (INR)) for each animal at each time point post-infection using the total bilirubin and creatinine values according to the original description for humans: MELD-XI = 5.11 x ln(bilirubin [mg/dL) + 11.76 x ln(creatinine [mg/dL] + 9.44) [18].

### RNA sequencing

Total RNA was extracted from WBC or liver from infected lambs using TRIzol (Invitrogen). Briefly, red blood cells (RBC) were lysed by mixing 2 ml of EDTA-blood with 10 ml of ammonium-chloride buffer (homemade), incubated for 10 minutes on ice; then centrifuged at 350 g for 5 minutes at 4°C and washed twice with ice-cold PBS with the same centrifugation conditions; then, 700 μl of TRIzol was added onto the remaining WBC. Samples in TRIzol (WBC or liver) were mixed with Chloroform:IAA (49:1; Sigma-Aldrich). After centrifugation at 12000g at 4°C for 15 minutes, the upper aqueous phase was transferred into a new 1.5 ml tube with 500 μl of 75% ethanol and further incubated at room temperature for 10 minutes. Then, the mixture was loaded into a NucleoSpin RNA kit (Macherey-Nagel) for RNA isolation following the manufacturer’s instructions. Samples were sent to the Next Generation Sequencing platform of the University of Bern, Switzerland, where RNA quality and concentration were measured, and samples with an RNA Quality Number (RQN) score ≥ 8 were sequenced on a NovaSeq 6000 instrument using an SP flow cell. The liver of the lamb found dead (L21, orange triangle in the Figs) and the blood sample of L19 collected at 3dpi yielded low RNA quality, and were therefore excluded from transcriptomic analyses.

### Bioinformatic analyses

As clinical, biochemical, pathological, and systemic immune responses were comparable between orally and nasally inoculated groups, all infected animals were pooled together for further transcriptomic analyses. Raw data were filtered and trimmed using Trimmomatic [71], discarding Illumina adapters and keeping only reads with minimum quality over 30, and minimum length of 50. The filtered reads were aligned against the texel sheep reference genome (Oar v3.1) using STAR [72] with default settings. Duplicate reads were removed using Picard’s [73] MarkDuplicates function. The number of reads mapping to a relevant feature (exon) was determined with subread’s featureCounts function, using the Oar_v3.1.100 annotation.

Differential gene expression analysis (DEA) was performed with DESeq2 [74]. Genes with less than 5 reads in at least half of the libraries were discarded. Genes were considered to be differentially expressed (DEG) if they had an adjusted p value of 0.05 or less.

Gene set enrichment analysis was performed using clusterProfiler [75], checking which gene ontology (GO) terms were significantly enriched (padj ≤ 0.05) in Biological Processes (BP), Molecular Function (MF), KEGG and Reactome pathways. As input, we used the sets of DEGs, divided them into groups of up- and down-regulated genes, converted the gene ensembl IDs to their human orthologs and calculated the significance for each group. The full set of sheep-to-human ortholog genes was used as universe.

BTM enrichment analysis was calculated using the GSVA package, using the “ssGSEA” method. Only clusters with a minimum group size of 5 and a maximum of 500 were considered. Gene set variation analysis (GSVA) was calculated using the GSVA [76] package, using the normalized expression of each sample as input. Method used for the calculation was “GSVA”, assuming a poisson distribution (kcdf=’poisson’), a minimum group size of 15 and maximum of 500. For the individual-level gene set variation analysis (GSVA) on longitudinal blood samples the BTM analysis was conducted grouping samples by disease outcome (recovering versus severe cases), and at different times: samples from recovering lambs were obtained at peak viremia (mostly 3 dpi, 7 dpi for L20) and during viremia decline (7 dpi, and 12 dpi for L20), whereas samples from fatal cases were collected at 3 dpi and at the last available time point before euthanasia (4–6 dpi). Raw sequencing reads are available from the European Nucleotide Archive under accession PRJEB127434.

### Histopathology and immunohistochemistry

Upon death or euthanasia, a macroscopic evaluation of sheep carcasses was performed, and organs were collected and fixed in 4% buffered formalin for two weeks. As in the previous study [7], tissues (olfactory bulb, frontal lobe, basal nuclei, hippocampus, cerebral cortex, thalamus, midbrain, pons, cerebellum and cervical spinal cord, spleen, kidney, liver, ileum, heart from all animals, as well as mammary gland and thymus from the ewes and lambs, respectively) were embedded in paraffin, cut at 4 μm thickness, and stained with hematoxylin and eosin (H&E) for histological examination. When present, lesions were scored semi-quantitatively by an ECVP board-certified pathologist (LGR) on a scale from 0 to 3 as follows: 0: none; 1: mild; 2: moderate; and 3: severe.

For IHC, formalin-fixed, paraffin-embedded liver sections were cut at a thickness of 2 µm, mounted on positively charged slides, dried for 30 min at 60°C, and loaded into an Immunostainer Leica Bond RX (Leica Biosystems; Melbourne, Australia) for automated immunolabelling. Liver slides were dewaxed using Bond Dewax solution (Leica Biosystems), followed by antigen retrieval by incubation with Tris EDTA (Bond Epitope Retrieval 2; pH 9). Then, liver slides were incubated with a rabbit polyclonal antibody for myeloperoxidase (MPO; cat. no. A0398; RRID: AB_2335676; DAKO, Agilent Technologies, Santa Clara, CA, USA) at 1:1000 for 15 minutes at room temperature. The following steps were performed using the Bond Polymer Refine Detection Kit (Leica Biosystems) reagents: Endogenous peroxidase blocking for 5 min using the Bond Peroxide Block (Leica Biosystems), followed by MPO detection using a poly-horseradish peroxidase (HRP)-IgG linked reagent (8 minutes). The colorimetric reaction was achieved by incubating the slides with 3,3’-diaminobenzidine tetrahydrochloride hydrase (DAB) for 8 minutes. Slides were finally counterstained with hematoxylin and mounted with Eukitt (Sigma-Aldrich).

The IHC was quantitatively assessed by automated digital pathology analysis using the Visiopharm software (Version 2024.07, Hørsholm, Denmark). The IHC glass slides were digitized with NanoZoomer S360 digital slide scanner (Hamamatsu Photonics K.K., Hamamatsu City, Japan) for whole slide image (WSI) analysis. WSI images were produced at 40x magnification, corresponding to 0.23 µm/pixel. The generated files were in the ‘.ndpi’ format. Each liver section was defined as ‘region of interest’ (ROI), which was fully assessed using two different Application Protocol Packages (APPs):

1. Tissue detection. The pixel classifier decision forest at magnification 1x was used to detect the available liver tissue on each slide and outline the tissue as ROI, which was subsequently fully assessed.
2. MPO antigen detection. A threshold classification based on the feature HDAB-DAB was used to detect and differentiate MPO-positive from MPO-negative liver parenchyma. The absolute MPO-positive tissue area (mm^2^) and the relative MPO-positive area (%) calculated as a proportion of the total assessed tissue area of each liver section, were calculated.

In both analytic steps, the generated ROIs and labels were manually reviewed and, when necessary, corrected on each slide by a board-certified pathologist (LGR) before the results were generated. This review was not blinded to group allocation, as the same pathologist had previously scored the histological lesions. Manual corrections were minimal and consisted mostly of excluding tissue artifacts.

### Statistics

GraphPad Prism 10 (GraphPad Software, Inc., La Jolla, San Diego, CA, USA) was used for data analysis and Fig generation. For each group of ewes or lambs, the area under the curve (AUC) was calculated for every measured parameter throughout the entire duration of the experimental period. For Figs 1 and 2 baseline reference values derive from age-, breed-, and protocol-matched neonatal lambs from a prior study under identical husbandry, sampling, and assay conditions [7]. No validated neonatal ovine reference intervals exist, and adult or other-breed values are not comparable, making these the appropriate reference. As these references are non-contemporaneous, comparisons against them are interpretive rather than confirmatory, and all primary conclusions rest on within-experiment contrasts. Normality was assessed for each dataset using the Shapiro–Wilk test. Area under the curve values, calculated per animal across the experimental period, met the assumption of normality and were compared by one-way ANOVA with Tukey *post hoc* test. Non-normally distributed measurements, most likely reflecting the small group sizes, were analyzed using non-parametric tests. For daily body weight gain, individual daily differences were determined using the Mann–Whitney U test with a Bonferroni *post hoc* test, which was also used to determine differences between the percentage of MPO^+^ area in the livers from severely ill lambs and the rest. Correlation analysis between different parameters was performed using Spearman’s Rho (ρ) analysis; the correlation was considered relevant with a ρ ≥ 0.40. A p value < 0.05 was considered statistically significant, and the specific p-value is specified in the figures.

## Acknowledgments

We thank Katarzyna Sliz, Daniel Brechbühl, Roman Troxler, Jan Salchli, and André Rohn for dedicated animal care; we are grateful to the biosafety team of the IVI for support and advice. We thank Marianne Bärtschi, Ursula Reinhart, Doris Röder-Hajek and Brigitte Tenisch from the Institute of Animal Pathology of the University of Bern for their excellent service in histology and Therese Waldburger and Petros Tsiridis from the Translational Research Unit of the University of Bern for their excellent service in IHC. We thank Pamela Nicholson (NGS Platform, University of Bern, Switzerland) for the bulk RNA sequencing, and the Interfaculty Bioinformatics Unit (IBU, University of Bern, Switzerland) for access to their compute cluster.

## Data Availability

All data underlying the figures are provided in S1 Data. The RNA sequencing data generated in this study have been deposited in the European Nucleotide Archive (ENA) at EMBL-EBI under accession number PRJEB127434.

## Contributions

Conceptualization: OGN and CB; Funding acquisition: OGN, CB, and AS. Methodology: FB, LGR, DE, MZ, AG, NT, KM and OGN; Investigation: FB, LGR, DE, MZ, AG, NT, KM, NR, AS, JC, and OGN; Formal analysis: FB, LGR, DE, CB, and OGN; Supervision: OGN; Visualization: FB, LGR, and OGN; Writing original draft: CB and OGN; Writing—review and editing: FB, LGR, DE, MZ, AG, NT, KM, NR, AS, JC, and OGN.

