## Supporting information for "Mucosal Wesselsbron virus infection of neonatal lambs reveals features resembling yellow fever hepatitis with neutrophil-enriched immunopathology"

### Supporting information captions

**S1 Fig. WSLV viral RNA loads in tissues and organs.** WSLV RNA levels were determined using RT-qPCR in tissues of the central nervous system (A; cerebellum, cortex, thalamus, and olfactory bulb), in lymphoid organs (B; tonsil, mandibular lymph node, inguinal lymph node, and thymus), and in visceral organs (C; spleen, and kidney) from WSLV-challenged lambs. The organs were collected at necropsy at 12 dpi or when humane endpoints were reached (L18.2 and L23; collected at 5 and 6 dpi, respectively), except for one lamb found dead (L21, collected from the dead lamb at 5 dpi). The absolute WSLV RNA levels are expressed as copies per gram of tissue. Distinct symbols represent different animals in each WSLV-inoculated group, severely ill animals are shown with a red bold symbol line on the day they reached humane endpoints or died. A dotted line indicates the LOD (500 RNA copies/g). No statistical analyses were performed.

**S2 Fig. Longitudinal GSVA profiles of blood transcriptional modules.** For the GSVA analysis, mRNA sequencing data from all WSLV-infected animals are shown grouped by sample collection day, and by BTM families for innate- (“antigen presentation”, “antiviral”, “inflammation”, “myeloid cells”, and “NK cells”; left y-axis color-specific boxes) and adaptive-related (“B cells”, “plasma cells”, “cell cycle”, and “T cells”; left y-axis color-specific boxes). The heatmap shows the enrichment scores (dark red upregulated, gray nonregulated, and dark blue downregulated).

**S1 Table. Challenged lambs’ information.**

**S2 Table. Clinical scoring checklist used to monitor Wesselsbron virus-infected sheep and to define humane endpoints.**

**S1 Checklist. ARRIVE guidelines 2.0 author checklist.**

S1 Fig.

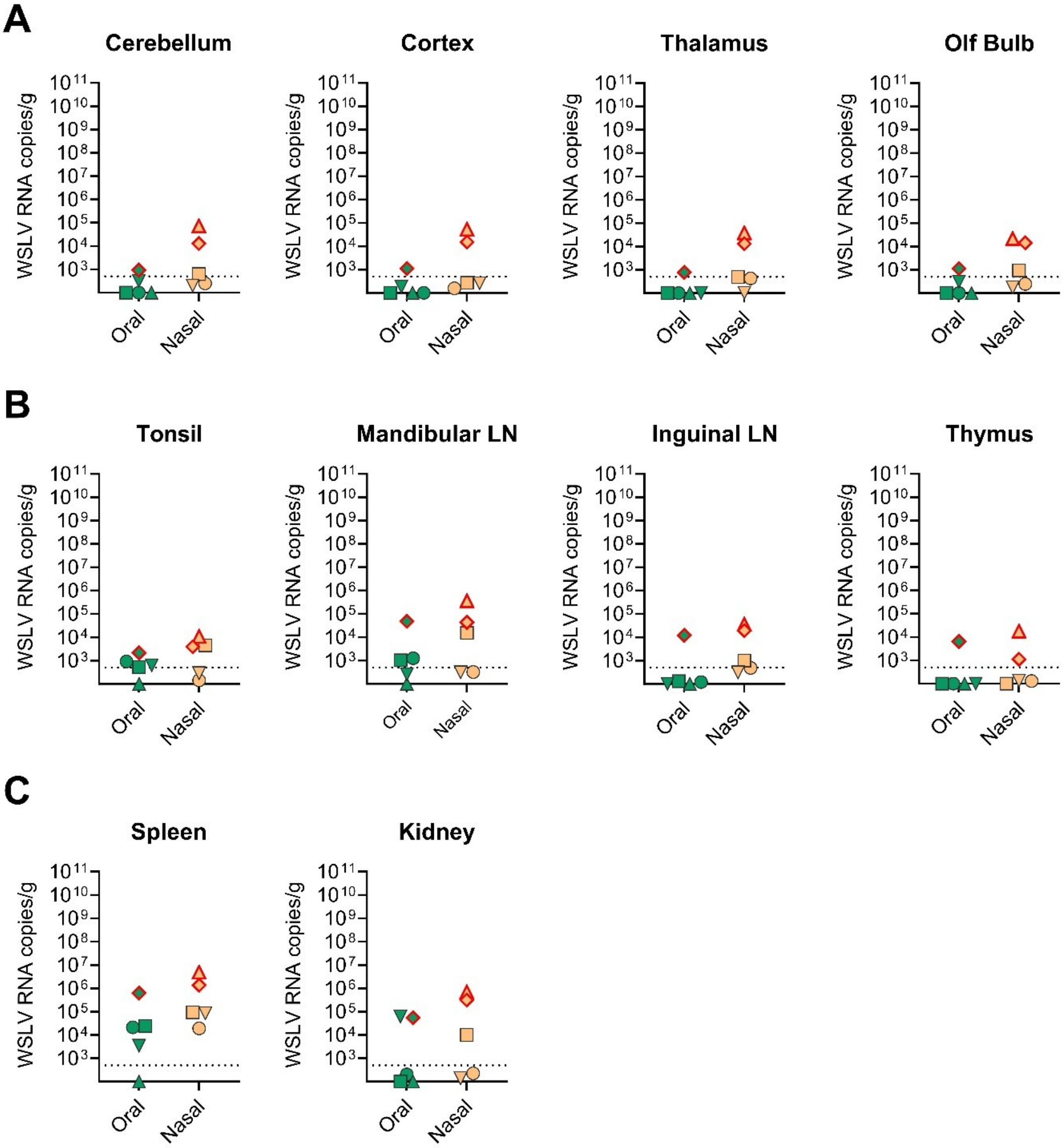

A
Cerebellum
WSLV RNA copies/g
$10^{11}$ $10^{10}$ $10^9$ $10^8$ $10^7$ $10^6$ $10^5$ $10^4$ $10^3$
Oral
Nasal
Cortex
WSLV RNA copies/g
$10^{11}$ $10^{10}$ $10^9$ $10^8$ $10^7$ $10^6$ $10^5$ $10^4$ $10^3$
Oral
Nasal
Thalamus
WSLV RNA copies/g
$10^{11}$ $10^{10}$ $10^9$ $10^8$ $10^7$ $10^6$ $10^5$ $10^4$ $10^3$
Oral
Nasal
Olf Bulb
WSLV RNA copies/g
$10^{11}$ $10^{10}$ $10^9$ $10^8$ $10^7$ $10^6$ $10^5$ $10^4$ $10^3$
Oral
Nasal
B
Tonsil
WSLV RNA copies/g
$10^{11}$ $10^{10}$ $10^9$ $10^8$ $10^7$ $10^6$ $10^5$ $10^4$ $10^3$
Oral
Nasal
Mandibular LN
WSLV RNA copies/g
$10^{11}$ $10^{10}$ $10^9$ $10^8$ $10^7$ $10^6$ $10^5$ $10^4$ $10^3$
Oral
Nasal
Inguinal LN
WSLV RNA copies/g
$10^{11}$ $10^{10}$ $10^9$ $10^8$ $10^7$ $10^6$ $10^5$ $10^4$ $10^3$
Oral
Nasal
Thymus
WSLV RNA copies/g
$10^{11}$ $10^{10}$ $10^9$ $10^8$ $10^7$ $10^6$ $10^5$ $10^4$ $10^3$
Oral
Nasal
C
Spleen
WSLV RNA copies/g
$10^{11}$ $10^{10}$ $10^9$ $10^8$ $10^7$ $10^6$ $10^5$ $10^4$ $10^3$
Oral
Nasal
Kidney
WSLV RNA copies/g
$10^{11}$ $10^{10}$ $10^9$ $10^8$ $10^7$ $10^6$ $10^5$ $10^4$ $10^3$
Oral
Nasal

S2 Fig.

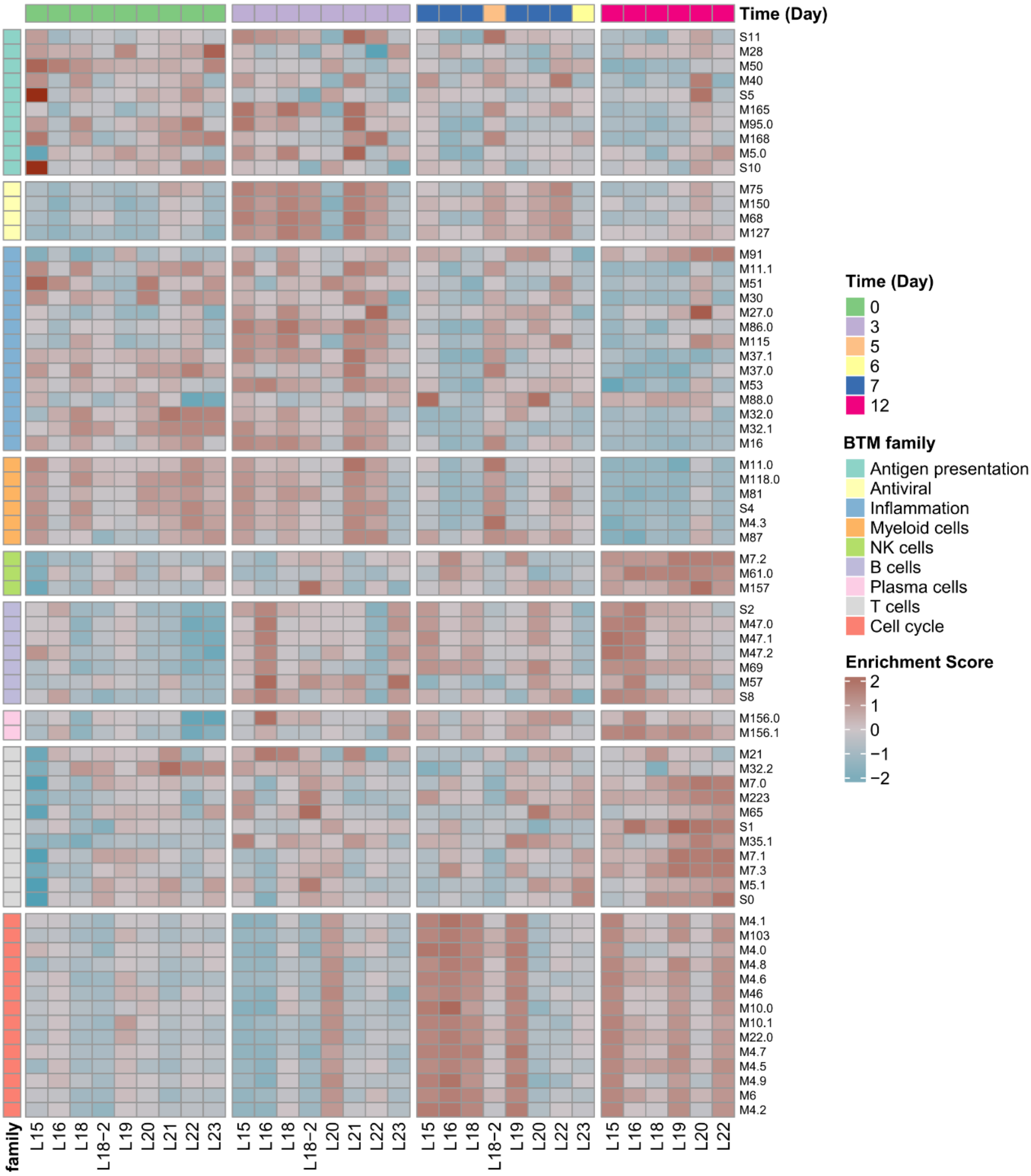

Time (Day)
S11
M28
M50
M40
S5
M165
M95.0
M168
M5.0
S10
M75
M150
M68
M127
M91
M11.1
M51
M30
M27.0
M86.0
M115
M37.1
M37.0
M53
M88.0
M32.0
M32.1
M16
M11.0
M118.0
M81
S4
M4.3
M87
M7.2
M61.0
M157
S2
M47.0
M47.1
M47.2
M69
M57
S8
M156.0
M156.1
M21
M32.2
M7.0
M223
M65
S1
M35.1
M7.1
M7.3
M5.1
S0
M4.1
M103
M4.0
M4.8
M4.6
M46
M10.0
M10.1
M22.0
M4.7
M4.5
M4.9
M6
M4.2
family
L15 L16 L18 L18−2 L19 L20 L21 L22 L23
L15 L16 L18 L18−2 L20 L21 L22 L23
L15 L16 L18 L18−2 L19 L20 L22 L23
L15 L16 L18 L19 L20 L22
Time (Day)
0
3
5
6
7
12
BTM family
Antigen presentation
Antiviral
Inflammation
Myeloid cells
NK cells
B cells
Plasma cells
T cells
Cell cycle
Enrichment Score
2
1
0
−1
−2

**S1 Table. Challenged lambs’ information.**

| | | | | **Age (in days)** | | |
|---|---|---|---|---|---|---|
| **Ewe ID** | **Lamb Sex** | **Lamb ID** | **Route** | **Inoculation** | **Virus detection** | **Euthanasia** |
| **1288** | Female | L15 | Oral | 12 | 14 | 24 (C) |
| **6921** | Male | L16 | | 11 | 13 | 23 (C) |
| **1286** | Male | L17 | | 11 | | 23 (C) |
| **7179** | Male | L18 | | 7 | 9 | 19 (C) |
| | Male | L18.2 | | 7 | 9 | 12 (S) |
| **1279** | Male | L19 | Nasal | 11 | 13 | 23 (C) |
| **1284** | Female | L20 | | 9 | 14 | 21 (C) |
| **6986** | Female | L21 | | 6 | 8 | 10-11* (S) |
| **1245** | Male | L22 | | 5 | 9 | 17 (C) |
| **5238** | Male | L23 | | 4 | 8 | 10 (S) |

*L21, found dead the morning of 5 dpi, assuming it succumbed to WSLV disease a few hours before due to lack of rigor mortis. (C) Convalescent. (S) Severely ill.

### S2 Table. Clinical scoring checklist used to monitor Wesselsbron virus-infected sheep and to define humane endpoints.

Annex 34.5, Version 2 (25 January 2024), approved under animal experimentation authorization BE69/2022 (cantonal veterinary authority, Bern, Switzerland).

#### Monitoring

After infection and on all days with clinical symptoms, body temperature and clinical score of the sheep (ewes and lambs) were assessed at least once a day by a veterinarian, and twice a day if criteria for discontinuation could be reached before the next day. When symptoms occurred, monitoring was performed by the same person whenever possible to ensure unbiased clinical assessment.

#### Criteria for discontinuation

To ensure that severity grade 2 was not exceeded, animals were euthanized immediately if they reached:

- a total clinical score of 13 or higher across all parameters, or
- a score of 3 for at least one of the parameters 1, 2, 3, 6 and 7.

#### Clinical scoring parameters

| Parameter | Criteria | Score |
|---|---|---|
| 1. Liveliness | Attentive (curious, stands up immediately) | 0 |
| | Slightly reduced (stands up hesitantly, but without help) | 1 |
| | Tired, gets up only when forced to, lies down again | 2 |
| | Somnolent, won't stand up for more than 24 h | **3** |
| 2. Body shape | Full stomach, “round” body | 0 |
| | Empty stomach | 1 |
| | Empty stomach, thinned body muscles | 2 |
| | Emaciated, backbone and ribs clearly visible | **3** |
| 3. Body weight | Daily increase in body weight | 0 |
| | Up to 5% of body weight loss | 1 |
| | 6 to 20% of body weight loss | 2 |
| | More than 20% of body weight loss | **3** |
| 4. Appetite | Greedy, hungry | 0 |
| | Eats slowly when fed | 1 |
| | Doesn't eat when fed, but sniffs food | 2 |
| | Doesn't eat at all, shows no interest in food | 3 |
| 5. Respiration | < 40 breaths per minute | 0 |
| | 40–80 breaths per minute | 1 |
| | 81–120 breaths per minute | 2 |
| | > 120 breaths per minute | 3 |
| 6. Walking (neurological symptoms) | Well-coordinated movements | 0 |
| | Hesitant walking, crossed-over legs are corrected slowly | 1 |
| | Distinct ataxia/hind lameness, able to walk | 2 |
| | Massive lameness, unable to walk for > 24 h | **3** |
| 7. Body tension (neurological symptoms) | Relaxed, straight back | 0 |
| | Stiffness and bent back while standing up, afterwards normal | 1 |
| | Bent back and stiff walking remains | 2 |
| | Prolonged cramps or severe neurological disorders | **3** |

57

NOTE: Please save this file locally before filling in the table, DO NOT work on the file within your internet browser as changes will not be saved. Adobe Acrobat Reader (available free here) is recommended for completion.

ARRIVE

### The ARRIVE guidelines 2.0: author checklist

#### The ARRIVE Essential 10

These items are the basic minimum to include in a manuscript. Without this information, readers and reviewers cannot assess the reliability of the findings.

| Item | | Recommendation | Section/line number, or reason for not reporting |
|---|---|---|---|
| **Study design** | 1 | For each experiment, provide brief details of study design including: | |
| | | a. The groups being compared, including control groups. If no control group has been used, the rationale should be stated. | Three groups: oral inoculation (5 lambs, 4 ewes), nasal inoculation (5 lambs, 5 ewes), mock-infected control (3 lambs). |
| | | b. The experimental unit (e.g. a single animal, litter, or cage of animals). | the individual lambs |
| **Sample size** | 2 | a. Specify the exact number of experimental units allocated to each group, and the total number in each experiment. Also indicate the total number of animals used. | $n = 5$ lambs per inoculated group, 3 controls, 13 lambs total. Ewes in inoculated groups $n = 4$ and $n = 5$, oral and nasal group, respectively; $n = 9$ total ewes. $N = 22$ total sheep |
| | | b. Explain how the sample size was decided. Provide details of any *a priori* sample size calculation, if done. | A priori power calculation is reported: 90% detection of WSLV RNA, power 0.8, standard error below 40%, $\alpha = 0.05$. |
| **Inclusion and exclusion criteria** | 3 | a. Describe any criteria used for including and excluding animals (or experimental units) during the experiment, and data points during the analysis. Specify if these criteria were established *a priori*. If no criteria were set, state this explicitly. | No a priori inclusion or exclusion criteria were established for animals. Humane endpoint criteria were defined a priori (S2 Table) and determined euthanasia, not exclusion form analysis. Post hoc exclusion |
| | | b. For each experimental group, report any animals, experimental units or data points not included in the analysis and explain why. If there were no exclusions, state so. | No animals were excluded from the study. Individual samples were excluded on technical grounds: the L21 liver was autolytic at necropsy (low RNA quality) and the L19 [illegible] |
| | | c. For each analysis, report the exact value of *n* in each experimental group. | Reported throughout; transcriptomics $n = 6$ convalescent, 2 severely ill, 3 control (Fig 5, Fig 7 legends) |
| **Randomisation** | 4 | a. State whether randomisation was used to allocate experimental units to control and treatment groups. If done, provide the method used to generate the randomisation sequence. | Ewes were bred by natural mating, and lambs were assigned to groups sequentially as they were born rather than by a formal randomisation procedure. Group allocation was therefore determined by lambing order and was not randomised. |
| | | b. Describe the strategy used to minimise potential confounders such as the order of treatments and measurements, or animal/cage location. If confounders were not controlled, state this explicitly. | As a consequence of sequential allocation, age at inoculation differed between lambs (4–11 days), and the control group was housed outside the containment facility. Clinical, virological, and biochemical reference values were derived from age-, [illegible] |
| **Blinding** | 5 | Describe who was aware of the group allocation at the different stages of the experiment (during the allocation, the conduct of the experiment, the outcome assessment, and the data analysis). | Blinding was not feasible during the in vivo phase, as group allocation was defined by the inoculation route and a single veterinarian (OGN) performed the inoculations, daily clinical scoring, and sampling. Histopathological scoring of necrotising hepatitis was performed blinded |
| **Outcome measures** | 6 | a. Clearly define all outcome measures assessed (e.g. cell death, molecular markers, or behavioural changes). | clinical score, body temperature, body weight, viremia and shedding by RT-qPCR, neutralising antibody titres, serum biochemistry with MELD-XI, gross and histopathology, hepatic viral load, MPO |
| | | b. For hypothesis-testing studies, specify the primary outcome measure, i.e. the outcome measure that was used to determine the sample size. | Detection of WSLV RNA in inoculated lambs was the outcome used for the priori sample size calculation. |
| **Statistical methods** | 7 | a. Provide details of the statistical methods used for each analysis, including software used. | GraphPad Prism 10; one-way ANOVA with Tukey post hoc on AUC; Mann–Whitney U for MPO+ area; Spearman correlation with $\rho \geq 0.40$ as biologically relevant and $p \leq 0.05$ significant. |
| | | b. Describe any methods used to assess whether the data met the assumptions of the statistical approach, and what was done if the assumptions were not met. | Normality was assessed per dataset (Shapiro–Wilk). Daily measurements were non-normally distributed and were analysed with non-parametric tests; per-animal AUC values met normality and were compared by |
| **Experimental animals** | 8 | a. Provide species-appropriate details of the animals used, including species, strain and substrain, sex, age or developmental stage, and, if relevant, weight. | Data provided in S1 table. |
| | | b. Provide further relevant information on the provenance of animals, health/immune status, genetic modification status, genotype, and any previous procedures. | Healthy Skudde lambs from the IVI breeding. WSLV negative prior experiment, no previous manipulations were performed before the experiment. |
| **Experimental procedures** | 9 | For each experimental group, including controls, describe the procedures in enough detail to allow others to replicate them, including:<br>a. What was done, how it was done and what was used.<br>b. When and how often.<br>c. Where (including detail of any acclimatisation periods).<br>d. Why (provide rationale for procedures). | Inoculation: $10^{6.5}$ TCID50/lamb of WSLV rSA999 in 5 ml sheep milk (oral) or $10^5$ TCID50/lamb intranasally, administered once on day 0 after separation from the |
| **Results** | 10 | For each experiment conducted, including independent replications, report: | |
| | | a. Summary/descriptive statistics for each experimental group, with a measure of variability where applicable (e.g. mean and SD, or median and range). | Results and figure legends; individual animal values are plotted for all parameters, with group means or medians shown where applicable. Underlying data are provided in S1 Data. |
| | | b. If applicable, the effect size with a confidence interval. | Not applicable; no effect size estimation with confidence intervals was performed. |
